# Toward understanding the biocircuitry of resilience heterogeneity among military operators undergoing extreme multidimensional stressors

**DOI:** 10.64898/2026.11.26.769184

**Authors:** Jacob A. Siedlik, J. Max Michel, Jeremy S. McAdam, Zachary A. Graham, Edward A. Cranford, Krystine Garcia-Mansfield, Patrick Pirrotte, Gary R. Cutter, Kana Meece, Sophia C. Bamman, Katherine Vanselow, Amritpal Kaur, Melissa N. Martinez, Ritin Sharma, Arny A. Ferrando, Kevin Gluck, Harris Lieberman, Lee Margolis, Jennifer Rood, Morley O. Stone, Stefan M. Pasiakos, Marcas M. Bamman

## Abstract

We execute a multimodal machine-learning framework to predict resilience and reveal key features among humans, followed by comparable stressors tested in vitro. We leverage elite military operators undergoing acute multifactorial stress, integrating serum proteomics and extracellular vesicle (EV)-derived transcriptomics with deep phenotyping to model resilience in each of four domains: cognitive, psychological, physical, and net protein balance. To mitigate the p >> n challenge of features to participants, we first restrict each model to its most influential input features to bolster model stability via hyperparameter tuning, followed by prediction with stratified cross-validation, featurization, and pathways analyses. We find excellent discrimination in 3 of 4 resilience domains: physical (AUC 0.894±0.097), net protein balance (AUC 0.862±0.083), and psychological (AUC 0.811±0.130). We discover shared inflammation and oxidative stress circuitry across psychological and physical domains. In cognitive resilience models we find only moderate discrimination (AUC 0.742±0.105) with linkage to protein quality control and cell cycle regulation. During in vitro stress experiments in primary human myotubes and neurons, we reveal serum from resilient operators indeed confers cellular resilience under certain conditions. Overall, we offer advances in the biocircuitry of stress resilience expected to help fuel future investigations and the ultimate pursuit of augmentation strategies.

## Introduction

Resilience, the capacity of a system to resist, adapt, recover, or grow from a challenge^1,2^, is a fundamental determinant of human health and performance. In biological systems, transient stress exposures often elicit adaptive responses that strengthen resilience to future stressors. However, when stress becomes sustained, multifactorial, or poorly regulated, it can disrupt systemic function, compromise performance, and increase long-term risk for injury and disease ^3^. Assessing resilience has traditionally relied on single domain (e.g., cognitive, molecular) and single feature (e.g., reaction time, cortisol) measures. However, these individual features fail to capture the complex biocircuitry that may explain widely heterogeneous resilience to stressors among individuals.

Systems science is increasingly used to understand resilience because interactions among physical, psychological, and cognitive systems extend beyond traditional disciplinary boundaries^4,5^. However, existing analytical approaches that integrate multiple domains struggle with high-dimensionality, statistical noise, and complex relationships characteristic of highly integrated datasets^6^. This is further complicated when trying to include high resolution molecular profiling, which can yield thousands of positively and negatively correlated individual features per molecular domain. As molecular -omics becomes more accessible, analyses that integrate them with comprehensive clinical, physical, psychological and cognitive phenotyping (i.e. phenomics) require frameworks capable of handling this multimodal complexity while avoiding the overfitting risks inherent to the limited sample sizes often utilized for these types of study designs^6–9^.

Real-world testbeds offer a unique opportunity to further our understanding of the complex pathways determining resilience while also discovering highly influential features; some of which may be actionable and tested in targeted intervention trials. Military personnel, particularly Special Operations Forces, routinely encounter multifactorial environmental and situational stressors (e.g., extreme temperatures or altitude, caloric deficit, sleep deprivation, social isolation, threat exposure, rapid decision-making under uncertainty) that simultaneously stress physical, cognitive, and psychological domains^10,11^. The U.S. Marine Forces Special Operations Command (MARSOC) 18-day Survival, Evasion, Resistance, and Escape (SERE) training provides an opportunity to assess a realistic, multifactorial stress environment. SERE involves multidomain stress that closely approximates operational conditions while still allowing for controlled and experimental investigation^12–16^ in the face of continual physical demands, severe caloric restriction, sleep deprivation, and psychological and cognitive stressors. Operational validity in a controlled setting makes SERE useful for testing new analytical frameworks to predict resilience and identify key features of the linked biocircuitry.

Within the context of SERE, we developed and evaluated a multimodal machine-learning framework with rigorous controls to predict domain-specific resilience outcomes from integrated molecular multiomics and phenomics data. We integrated circulating proteomics and serum extracellular vesicle (EV)-derived transcriptomics with physiological, cognitive, psychological, and metabolic assessments to predict resilience across operationally relevant outcomes in four domains: cognitive (vigilance), psychological (mood), physical (fat-free mass), and a systemic stable isotope tracer-based assessment of whole-body net protein balance (NPB) which impacts all systems/domains. We demonstrate feasibility of circuit-aware resilience prediction and its extension to in vitro models that enable interrogation of meaningful circulating factors, together providing a robust pipeline for future research that can fuel promising directions for resilience enhancement.

## Results

### Unbiased clustering yields resilient vs. non-resilient classifications

We noted substantial inter-individual heterogeneity anchored to each individual’s change score in a primary endpoint within each of the four resilience domains, and used unbiased K-means clustering to classify resilient vs. non-resilient for predictive modeling (**Figure 1A-D**). In three of four outcome domains, participant count in the resilient cluster exceeded the non-resilient cluster (cognitive: 34 vs. 29; psychological: 40 vs. 23; NPB: 34 vs. 24). In contrast, resilient cluster membership was much lower than non-resilient in the physical (fat-free mass) domain (15 vs. 53), consistent with the metabolic stress imposed by severe caloric restriction and elevated energy expenditure during SERE training. Predictive modeling and featurization were based on these resilience clusters in each domain.

**Figure 1.**
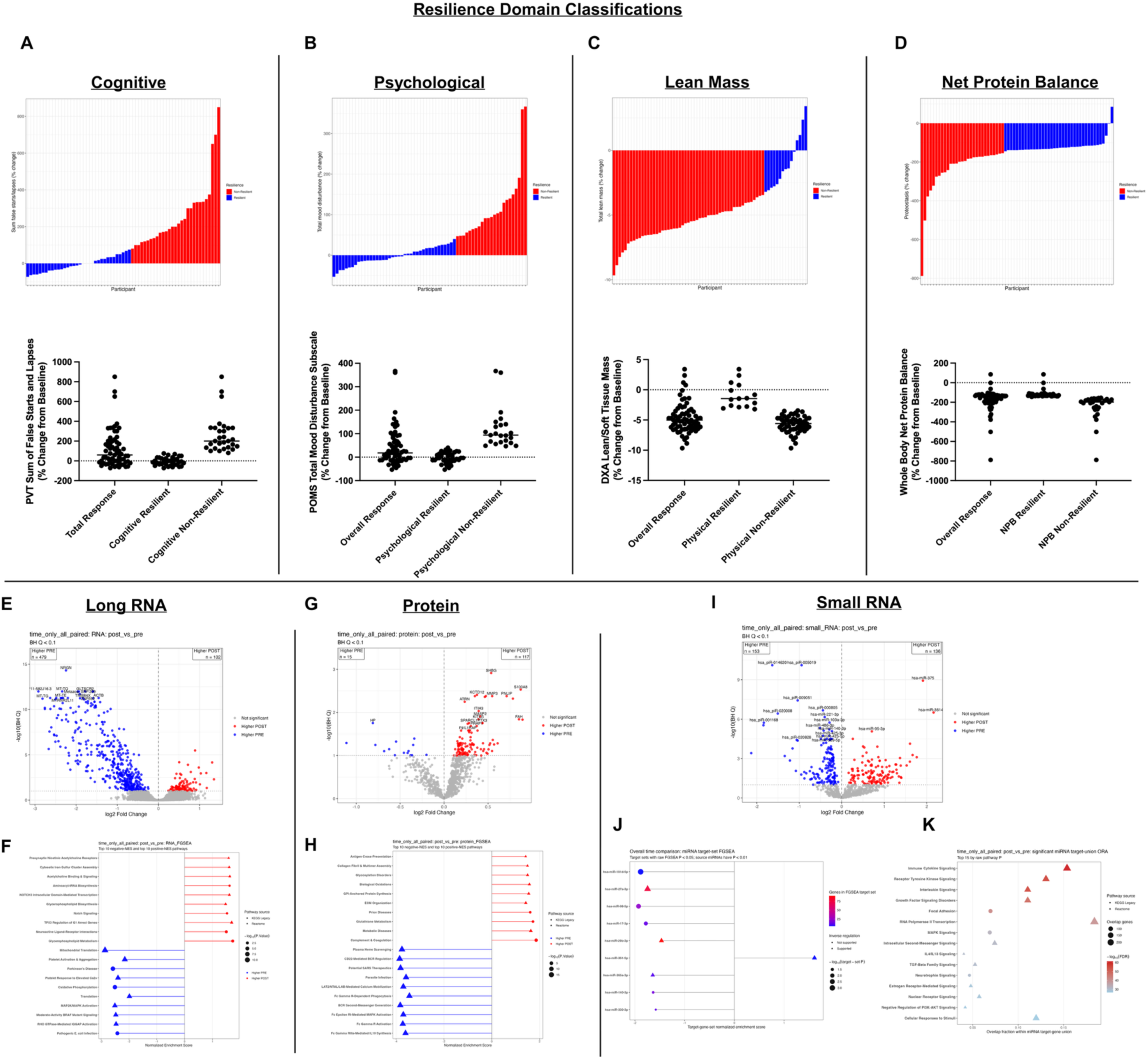
Stress induction with SERE protocol and resilience classifications in four domains. Legend: Waterfall plots and individual value plots for resilient vs. non-resilient individuals for the variables that defined resilience for (A) cognitive resilience (PVT sum of false starts and lapses); (B) psychological resilience (percent change in POMS total mood disturbance); (C) physical resilience (percent change in fat-free mass); (D) net protein balance resilience (percent change in whole-body net protein turnover). Volcano plots showing targets significant (Q < 0.1) for baseline to post-stress for RNA (E) protein (G), and small RNA (I) where red denotes upregulation at post-stress and blue denotes downregulation at post-stress. Log_2_ Fold Change is presented on the x-axis, and -log10(Q Value) is presented on the y-axis. Lollipop plots denoting pathway analysis through FGSEA for overall group comparison are presented for RNA (F) and Protein (H), where red denotes enrichment at post-stress and blue denotes depletion at post-stress. Normalized enrichment score is denoted on the x-axis, and symbols denote the database from which the pathway was identified (Triangle = KEGG, Circle = Reactome). Symbol size represents -log10(P Value). (J) Shows results of FGSEA performed on high confidence targets (from miRTarBase) identified for each miR reaching significance (Q < 0.1). Gene sets reaching P < 0.05 are presented. Normalized enrichment score of the miR target subset is on the x-axis and symbol size represents -log10(P Value). Symbol color denotes the number of genes used for FGSEA from that miRNA’s high confidence targets. Symbol shape denotes the presence (or lack thereof) of an inverse pattern between miR expression and its RNA targets. (G) shows ORA of high confidence miR targets. Symbol represents the database from which the pathway was derived (triangle = KEGG, circle = Reactome), symbol size represents overlapping genes within that pathway, symbol color represents -log10(P Value), and placement on the x-axis represents the number of overlapping high confidence RNA targets within a pathway normalized to the total number of high confidence RNA targets. Abbreviations: PVT: Psychomotor Vigilance Test; POMS: Profile of Mood States.

### SERE-induced systemic stress is detected across -omes

We first assessed the overall stress impact of SERE training irrespective of resilience cluster by performing baseline to post-stress differential expression (DE; long and small transcriptomes) and differential abundance (DA; proteome) analyses. Among EV-derived long RNA, we found 581 DE genes after SERE (Q<0.1; 102 higher, 479 lower, **Figure 1E**) corresponding to enrichment of autonomic nervous system signaling and depletion of mitochondrial and translation related pathways (**Figure 1F**). In the serum proteome we found 132 DA proteins after SERE (117 higher, 15 lower, **Figure 1G**) corresponding to enrichment of extracellular matrix / collagen remodeling pathways and depletion primarily of Fc receptor/B-cell signaling (**Figure 1H**). Among EV-derived small RNA, 289 were DE after SERE (136 higher, 153 lower, **Figure 1I**). For Fast Gene Set Enrichment Analysis (FGSEA) and pathways analysis we focused on the small RNA subset of DE miRNA, identifying high-confidence mRNA targets of each via miRTarBase. **Figure 1J** denotes the DE miRNA linked to each of the nine FGSEA target sets with P<0.05. Four of these nine demonstrated opposite directionality as might be expected (e.g. mRNA targets down, miRNA up or vice versa). Pooled Over-Representation Analysis (ORA) of the high-confidence functional targets of these miRNAs suggest enrichment of cytokine signaling and receptor tyrosine kinase (RTK) signaling (**Figure 1K**). Overall these data demonstrate the multidimensional stressors of SERE training induced marked systemic effects on the circulating proteome and EV long and small transcriptomes.

### Feature budgets were optimized prior to predictive modeling

Prior to predictive modeling we optimized feature budgets via grid search (out-of-fold AUC) across predefined ranges of candidate molecular and phenomic feature counts to mitigate feature-count bias and over-fitting in the final models. Such hyperparameter tuning enabled a systematic evaluation of all combinations of predefined molecular and phenomic feature counts within the specified ranges, allowing identification of the feature budget that maximized predictive performance under cross-validation. Each candidate configuration was evaluated using cross-validation, and the optimal feature budget was selected in a resilience domain-specific manner based on maximal mean cross-validated AUC. Feature selection was performed independently within each training fold to prevent information leakage. The resultant feature combinations used in final predictive models were defined by the combination yielding the highest AUC in each domain: Physical/FFM AUC = 0.823 at 50 molecular and 30 phenomic features; Psychological/POMS = 0.896 at 300 molecular and 30 phenomic features; Net protein balance/WBPT AUC = 0.843 at 50 molecular and 30 phenomic features; and Cognitive/PVT = 0.775 at 500 molecular and 20 phenomic features. Grid search results are shown in **Supplemental Figure 1**.

### Predictive models yield strong performance in 3 of 4 resilience domains

We tested Extreme Gradient Boosting (XGBoost) models as the primary classification framework. Predictor matrices corresponding to baseline and post-stress were concatenated to allow simultaneous modeling of pre-stress and post-stress features. See Methods for details on model evaluation, addressing class imbalance, hyperparameter tuning, boosting optimization, and cross-validation. In brief, we applied conservative early stopping criteria and repeated evaluation across folds to reduce the risk of overfitting and improve model stability. Within each resilience domain, final predictions were generated for each held-out fold and aggregated to produce out-of-fold predictions for the full dataset. Model performance in each resilience domain is summarized in **Figures 2-5** as mean ± standard deviation AUC across folds, with ensemble performance derived from pooled out-of-fold predictions. Overall, the stability-informed methods resulted in strong cross-validated performance for discriminating resilient vs. non-resilient classes in physical (AUC = 0.894 ± 0.097, **Figure 2G**), psychological (AUC = 0.811 ± 0.130, **Figure 3G**), and NPB (AUC = 0.862 ± 0.083, **Figure 4G**) domains. We found only moderate predictive performance in the cognitive resilience domain (AUC = 0.742 ± 0.105, **Figure 5G**). We identified the most influential features of each predictive model via stability-weighted SHAP features, enabling stable, fold-aggregated estimates of feature importance and directionality.

**Figure 2.**
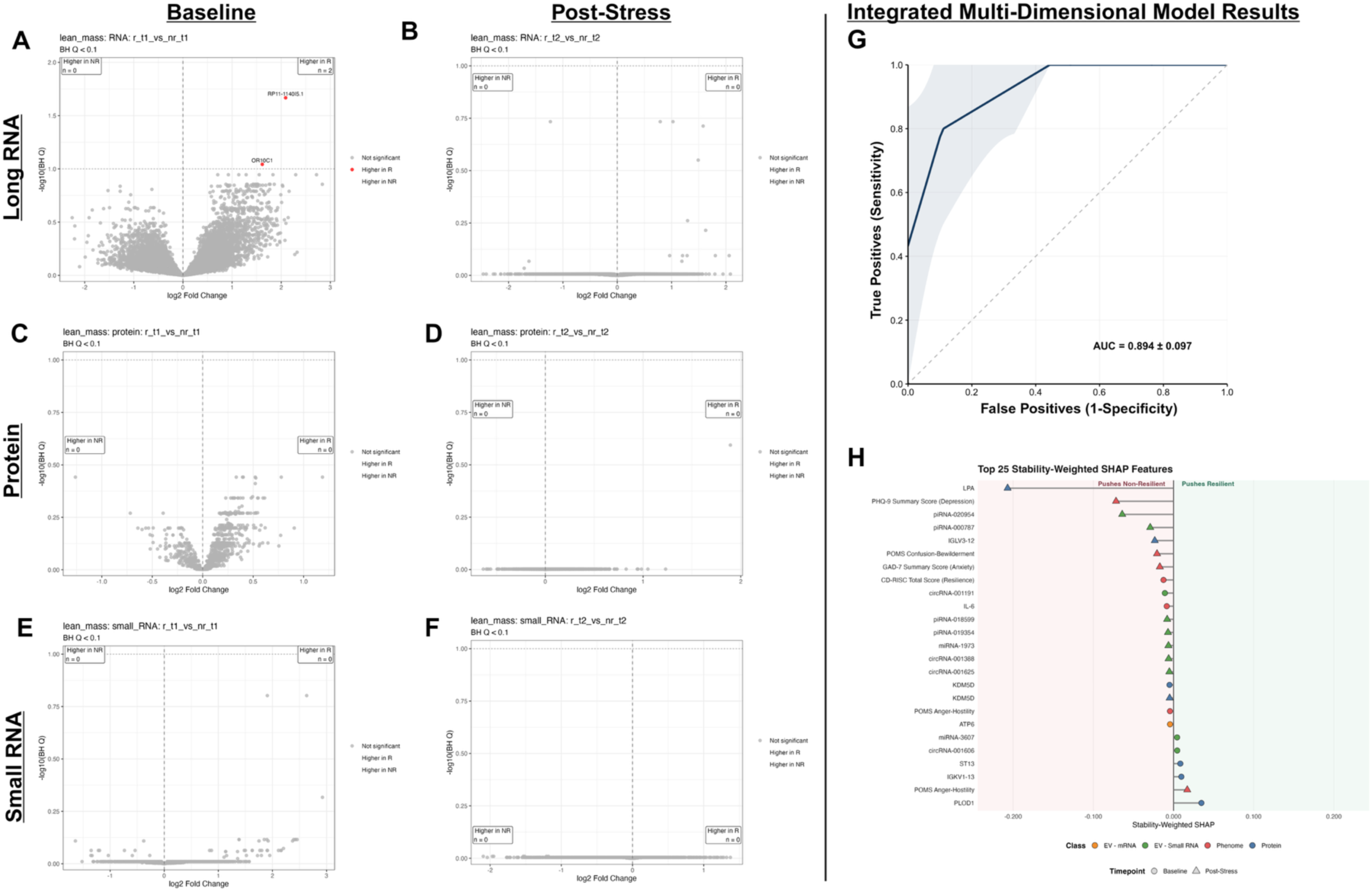
Physical resilience circuitry. Legend: Volcano plots showing targets significant (Q < 0.1) for physical resilient vs. physical non-resilient at baseline and post-stress for EV-derived long RNA (A-B) protein (C-D), and EV-derived small RNA (E-F) where red denotes upregulation in physical resilient and blue denotes upregulation in physical non-resilient. Log_2_ Fold Change is presented on the x-axis, and -log10(Q Value) is presented on the y-axis. (G) Cross-validated receiver operating characteristic (ROC) curve for XGBoost classifier predicting physical (lean mass retention) resilience (n=68; 15 resilient, 53 non-resilient). Mean AUC = 0.894 ± 0.097 across 5-fold cross-validation. Gray shading indicates 95% confidence intervals. (H) Top 25 SHAP feature importance rankings showing candidate molecular signatures distinguishing physical resilient (right, green shaded background, positive SHAP values) from physical non-resilient (left, red shaded background, negative SHAP values) individuals.

**Figure 3.**
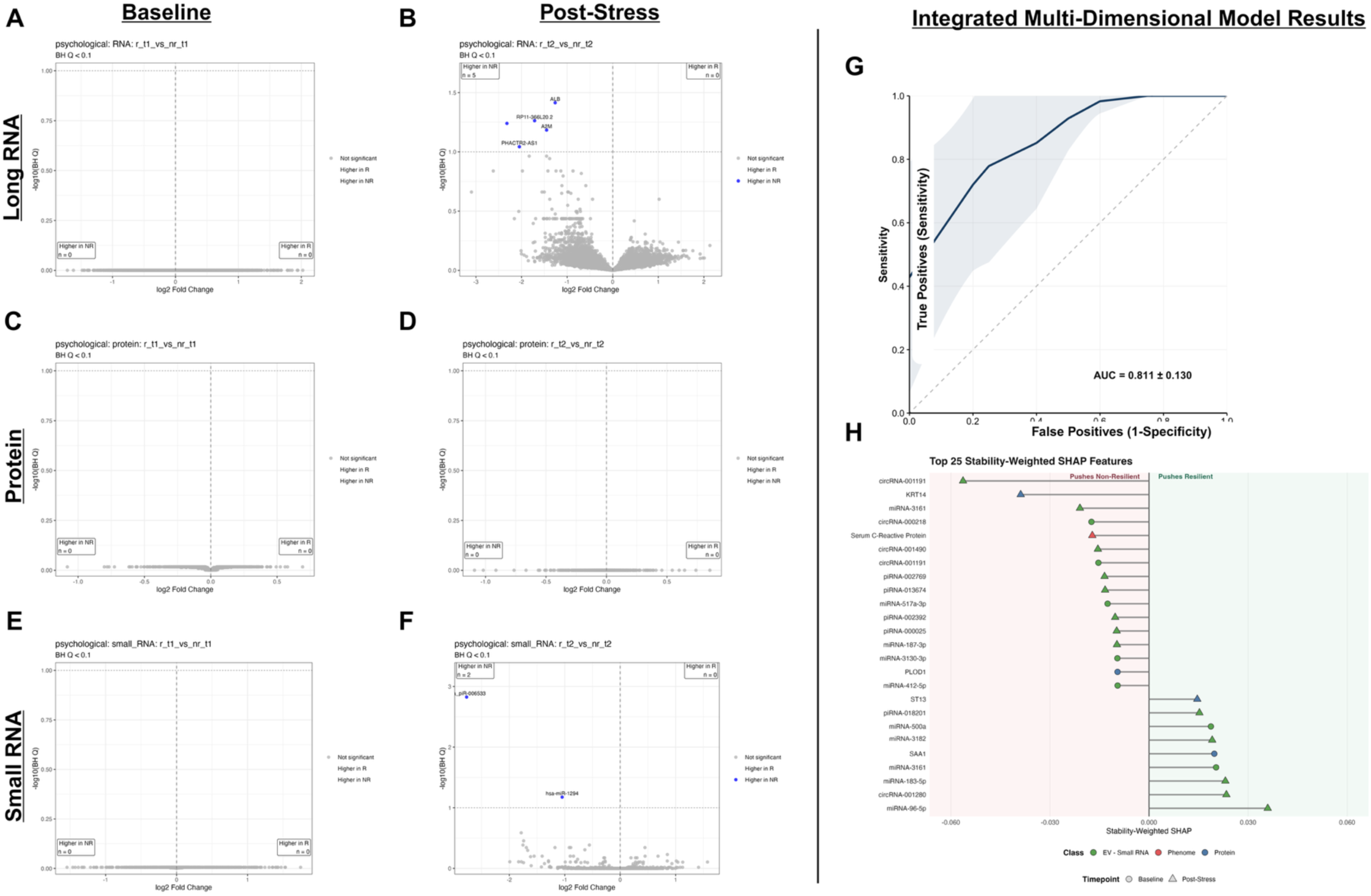
Psychological resilience circuitry. Legend: Volcano plots showing targets significant (Q < 0.1) for psychological resilient vs. psychological non-resilient at baseline and post-stress for EV-derived long RNA (A-B) protein (C-D), and EV-derived small RNA (E-F) where red denotes upregulation in psychological resilient and blue denotes upregulation in psychological non-resilient. Log_2_ Fold Change is presented on the x-axis, and -log10(Q Value) is presented on the y-axis. (G) Cross-validated receiver operating characteristic (ROC) curve for XGBoost classifier predicting psychological (total mood disturbance) resilience (n=63; 40 resilient, 23 non-resilient). Mean AUC = 0.811 ± 0.130 across 5-fold cross-validation. Gray shading indicates 95% confidence intervals. (H) Top 25 SHAP feature importance rankings showing candidate molecular signatures distinguishing psychological resilient (right, green shaded background, positive SHAP values) from psychological non-resilient (left, red shaded background, negative SHAP values) individuals.

**Figure 4.**
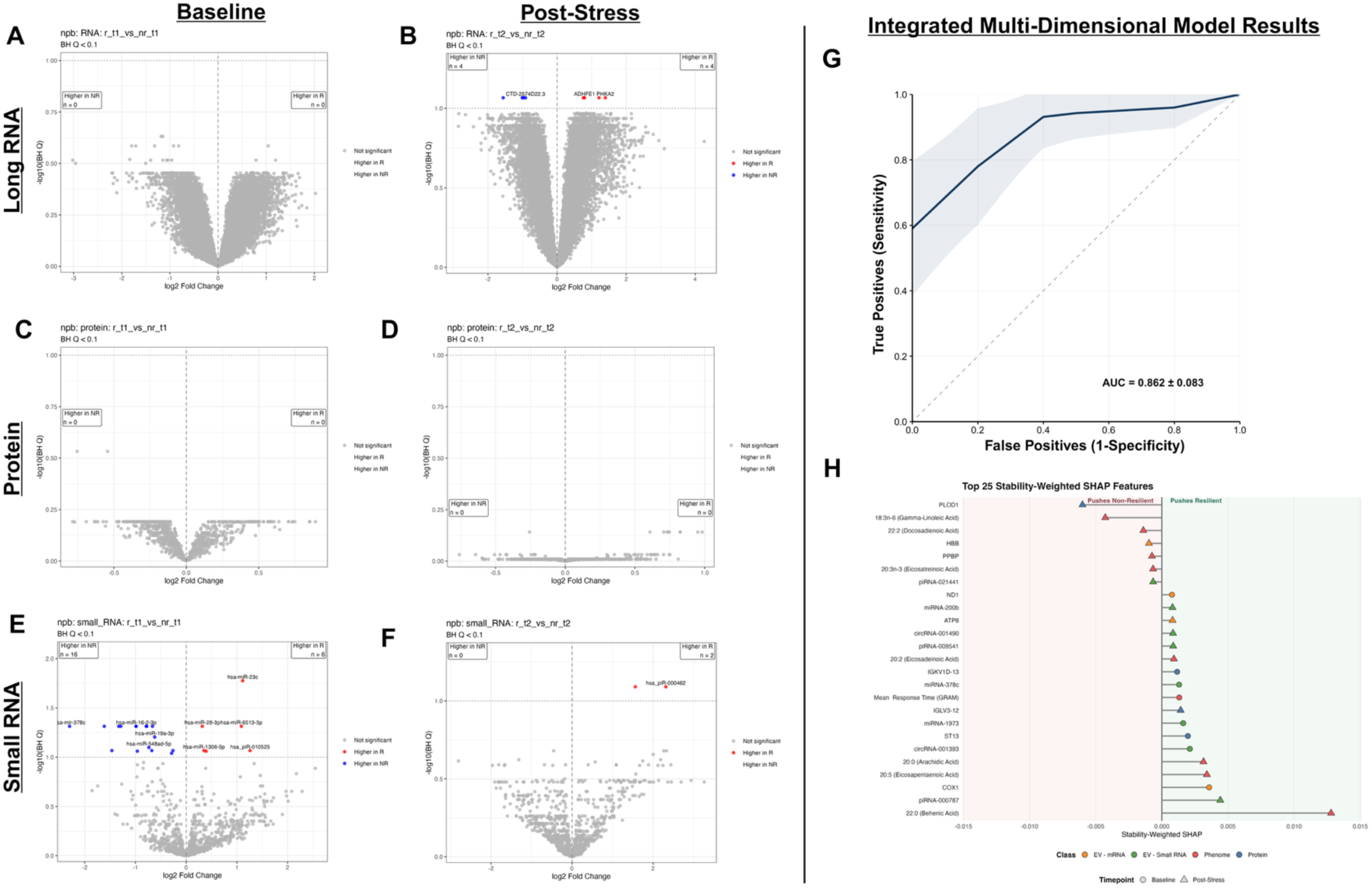
Net protein balance (NPB) resilience circuitry. Legend: Volcano plots showing targets significant (Q < 0.1) for net protein balance resilient vs. net protein balance non-resilient at baseline and post-stress for EV-derived long RNA (A-B) protein (C-D), and EV-derived small RNA (E-F) where red denotes upregulation in NPB resilient and blue denotes upregulation in NPB non-resilient. Log_2_ Fold Change is presented on the x-axis, and -log10(Q Value) is presented on the y-axis. (G) Cross-validated receiver operating characteristic (ROC) curve for XGBoost classifier predicting NPB resilience (n=58; 34 resilient, 24 non-resilient). Mean AUC = 0.862 ± 0.083 across 5-fold cross-validation. Gray shading indicates 95% confidence intervals. (H) Top 25 SHAP feature importance rankings showing candidate molecular signatures distinguishing NPB resilient (right, green shaded background, positive SHAP values) from NPB non-resilient (left, red shaded background, negative SHAP values) individuals.

**Figure 5.**
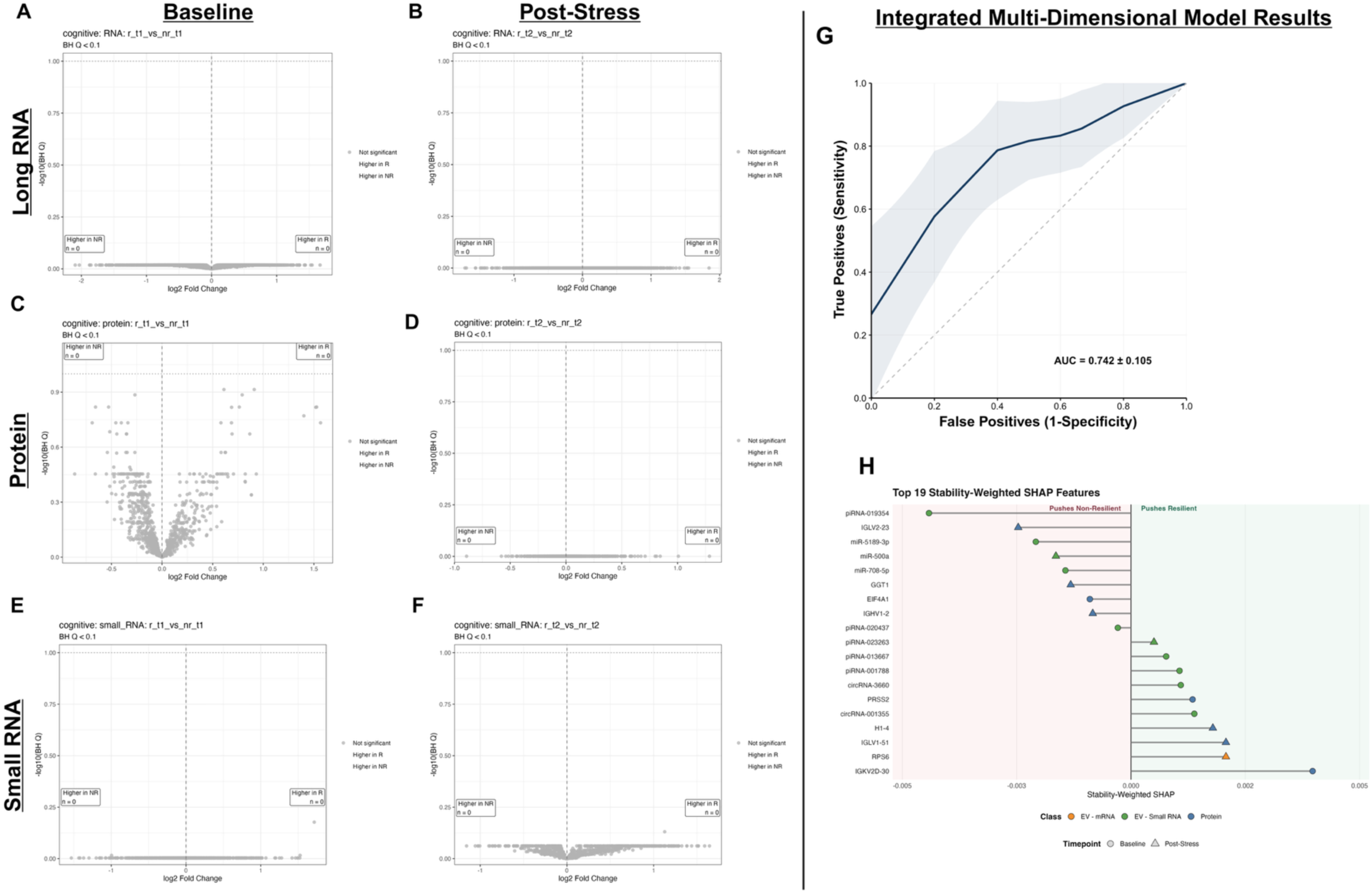
Cognitive resilience circuity. Legend: Volcano plots showing targets significant (Q < 0.1) for cognitive resilient vs. cognitive non-resilient at baseline and post-stress for EV-derived long RNA (A-B) protein (C-D), and EV-derived small RNA (E-F) where red denotes upregulation in cognitive resilient and blue denotes upregulation in cognitive non-resilient. Log_2_ Fold Change is presented on the x-axis, and -log10(Q Value) is presented on the y-axis. (G) Cross-validated receiver operating characteristic (ROC) curve for XGBoost classifier predicting sustained attention resilience (n=63; 34 resilient, 29 non-resilient). Mean AUC = 0.742 ± 0.105 across 5-fold cross-validation. Gray shading indicates 95% confidence intervals. (H) Top 19 SHAP feature importance rankings showing candidate molecular signatures distinguishing cognitive resilient (right, green shaded background, positive SHAP values) from cognitive non-resilient (left, red shaded background, negative SHAP values) individuals.

**Figure 6.**
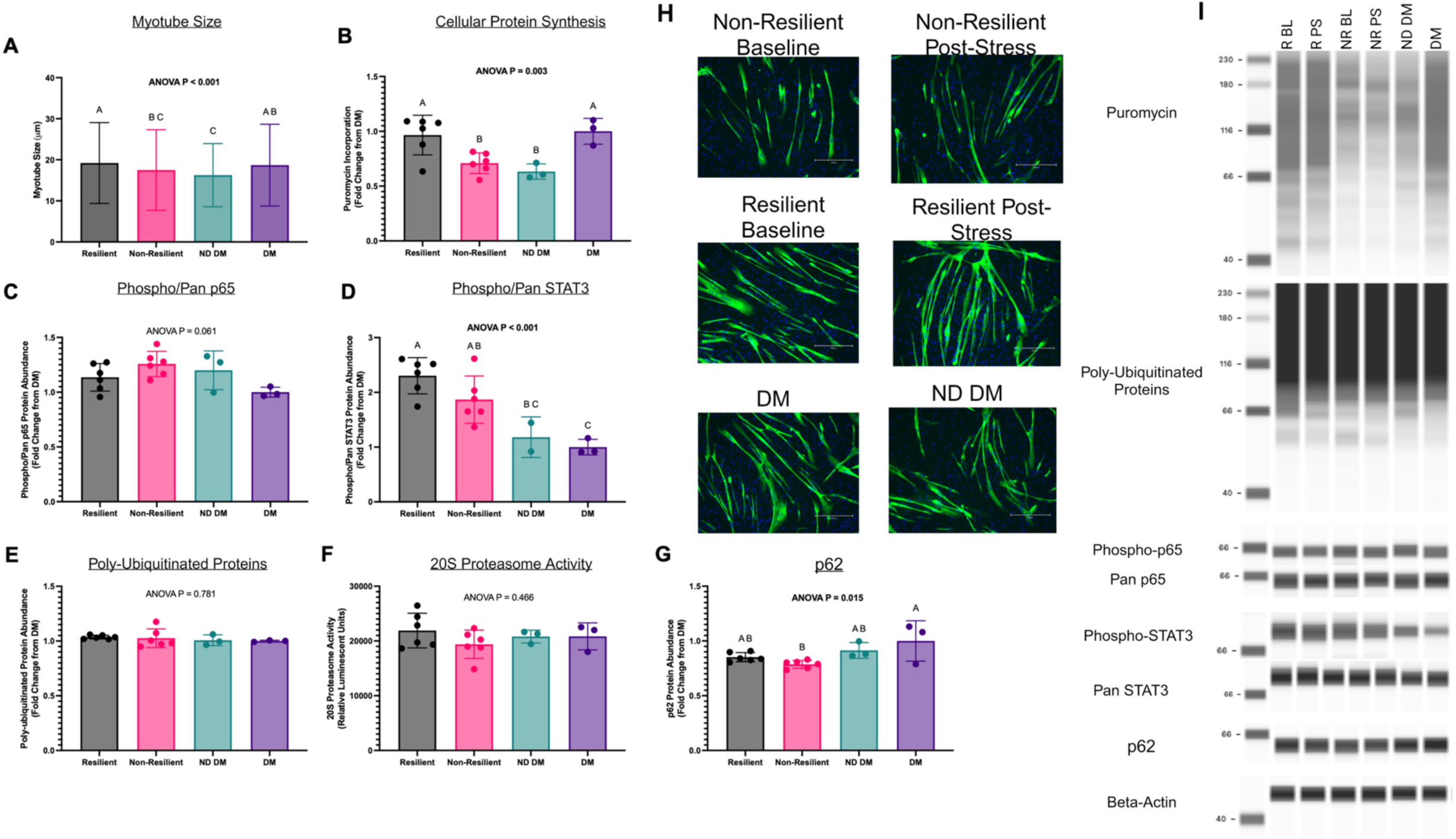
Resilient serum increases myotube size and protein synthesis to non-nutrient deprived levels in primary human myotubes. Legend: Primary human myotube responses to nutrient deprivation. Data are presented with mean and standard deviation bar graphs with or without individual data points for N=6 resilient and non-resilient and N=3 ND DM and DM. Results for (A) myotube size for experimental treatments, (B) protein synthesis measured via 30-minute puromycin incorporation, (C) Phosphorylated/Pan p65 protein abundance, (D) Phosphorylated/Pan STAT3 protein abundance, (E) p62 protein abundance, (F) poly-ubiquitinated protein abundance, and (G) 20S proteasome activity. All protein abundance values are normalized to beta-actin and expressed as fold change from DM. (H) contains representative images of myosin heavy chain in all myotubes, and (I) contains representative ProteinSimple Simple Western blot images. Abbreviations: ND: nutrient deprivation, DM: differentiation media, BL: baseline, PS: post-stress.

### Circuitry of physical resilience (fat-free mass)

We defined physical resilience as the ability to mitigate FFM loss during the multi-stressor SERE course which included severe caloric restriction during the final few days^12–14^. Participants classified as non-resilient lost on average 5.7% of total FFM compared to an average of -1.0% among resilient (within the test-retest noise of repeated whole body DXA scans). Traditional DE/DA analyses of the EV-derived long and small transcriptomes and serum proteome before and after SERE (**Figure 2A-F**) yielded only two features different at Q<0.1 between resilient and non-resilient: baseline expression of the OR10C1 gene and a lncRNA. On the other hand, from the final predictive model yielding strong discrimination (**Figure 2G**), 44 features were assigned a SHAP contribution score different from zero, 13 of which pushed toward resilient and 31 toward non-resilient. The top 25 most influential SHAP features are presented in **Figure 2H** (6 push toward resilient, 19 push non-resilient). Of note, all five molecular features pushing toward resilient are baseline features, the most influential being PLOD1 from the serum proteome. PLOD1 is an enzyme essential for maintaining extracellular matrix (ECM) structural integrity. Two additional baseline proteins favoring resilience include IGKV1-13 linked to immunoglobulin-mediated immune responses and ST13, a co-chaperone helping regulate heat shock protein folding and overall protein stability and cellular stress responses. Remaining baseline molecular features of physical resilience include miR-3607, linked to apoptosis, tumor size regulation, and survival in hepatocytes^17^, and circRNA-001606 (function(s) unknown). The only post-stress feature pushing toward resilient is the POMS anger-hostility subscore.

The 19 top SHAP features pushing toward non-resilience (7 phenomic, 8 small RNAs, and 4 proteins) suggest non-resilience in the physical domain is dominated by post-stress circuitry (13/19 are post-stress features). Post-stress serum lipoprotein(a) (LPA) from the phenome is the most influential feature, suggesting lipid oxidation and transport^18^, and possibly risk of blood clots or plaque accumulation, contribute to compromised physical resilience. Other influential post-stress phenome features include PHQ-9 depression, POMS confusion-bewilderment, and GAD-7 anxiety, suggesting linkage among negative psychological responses to SERE and being less successful at mitigating FFM loss. Interestingly, self-assessment of resilience (via CD-RISC) prior to SERE was an influential feature of non-resilience, as was baseline serum level of the inflammatory cytokine IL-6. From the serum proteome, post-stress IGLV3-12 pushed toward non-resilience, suggesting differential regulation of the adaptive immune response to SERE. Both baseline and post-stress KDM5D, a lysine demethylase protein, were influential features of physical non-resilience, opening the possibility that chromatin accessibility is a factor between resilience classes^19^. Among the 8 EV-derived small RNA species pushing toward non-resilience, only miR-1973 has been fairly well characterized, implicated in thermal injury^20^ and the EV biology of certain breast cancers. The lone EV-derived mRNA among influential SHAP features was baseline expression of *ATP6*, a subunit of ATP synthase (mitochondrial complex V) encoded in the mitochondrial genome.

### Circuitry of psychological resilience (POMS total mood disturbance)

We defined psychological resilience as little to no worsening of POMS total mood disturbance at the conclusion of grueling SERE training. Participants classified as non-resilient saw a substantial worsening of mood (average +120.4%) vs. no worsening (-3.5%) among resilient. Traditional DE/DA analyses between resilient vs. non-resilient revealed only seven molecular features at Q<0.1; all noted post-stress (5 mRNAs, 2 small RNAs) and all higher in non-resilient (**Figure 3A-F**) including the protein-coding genes for albumin (*ALB*) and *A2M*, a macroglobulin protease inhibitor that serves as a carrier for cytokines and growth factors, and miR-1294, a tumor suppressor. From the final predictive model yielding strong discrimination (**Figure 3G**), 85 features were assigned a SHAP contribution score different from zero (39 push resilient, 46 push non-resilient). The 25 most influential SHAP features are presented in **Figure 3H**. Seven of nine features pushing toward psychological resilience are EV-derived small RNA (5 miRs, 1 piRNA, 1 circRNA) with the remaining two influential features from the serum proteome. Post-stress influential miRs include miR183-5p involved in hypoxia adaptation and mitochondrial complex I activity^21^, miR-96-5p involved in senescence-associated transcriptional remodeling^22^, and miR-3182 which can suppress mTOR activity^23^. Influential miRs at baseline include miR-3161 and miR-500a-5p; the latter can regulate NRF2-associated genes as a part of an oxidative stress response^24^. The two proteins contributing to psychological resilience are post-stress ST13, a co-chaperone that supports HSP70/90 and thus protein folding^25^ (baseline value also present for physical resilience), and baseline SAA1, an acute-phase inflammatory protein^26^ that regulates immune cell recruitment to injury sites.

Top SHAP features contributing to non-resilience are dominated by small RNAs with 8 post-stress and 5 baseline EV-derived small RNAs. Influential features include baseline miR-3130-3p, miR-517-3p, and miR412-5p and post-stress miR187-3p. miR-3130-3p is implicated in suppressing lipid peroxidation^27^, whereas both miR-187-3p and miR-517a-3p help regulate responses to hypoxia^28,29^. miR-412-5p promotes the nuclear retention of p53 and can alter angiogenic programs^30^. miR187-3p appears to be a negative regulator of inflammation by targeting TNF and IL-6 inflammatory pathways. Both baseline and post-stress circRNA-001191 pushed toward non-resilience classification. This circRNA has been shown to be DE in disease states and a regulator of angiogenesis programs through circRNA-miRNA-mRNA networks^31,32^. Post-stress KRT14, a protein involved in epithelial cell regeneration after injury^33^, is the second most influential feature of psychological non-resilience. Baseline levels of the ECM-integrity related protein PLOD1 push toward non-resilience in the psychological domain, which is opposite the linkage of baseline PLOD1 to resilience in the physical domain. Finally, post-stress C-Reactive Protein from the phenome – a hallmark stress responsive, pro-inflammatory protein – was linked to psychological non-resilience^34^.

### Circuitry of systemic net protein balance resilience

We modeled systemic net protein turnover – determined by stable isotope tracer methodology in the parent study – as a valuable index of net protein balance (NPB). True balance would suggest proteostasis; however, this was not the case. The mean change score among non-resilient was -254.7% vs. -115.3% among resilient, indicating most all were susceptible to net protein losses during the multi-stressor SERE training but the magnitude of NPB disruption was ∼2X in non-resilient. Traditional DE/DA analyses between resilient vs. non-resilient revealed 8 long RNAs DE post-stress with 4 higher in resilient including ADHFE1 encoding a mitochondrial matrix enzyme and 4 higher in non-resilient, 22 small RNAs DE at baseline (6 higher in resilient, 16 higher in non-resilient), and 2 small RNAs DE post-stress (both higher in resilient) (**Figure 4A-F**). From the final model of NPB resilience classification yielding strong predictive power (**Figure 4G**), 35 features were assigned a SHAP contribution score different from zero, 24 of which pushed toward resilient and 11 toward non-resilient with the top 25 presented in **Figure 4H**. Four of the most influential features of NPB resilience are post-stress circulating fatty acids (eicosadeinoic acid, arachidic acid, eicosapentaenoic acid, behenic acid) from the phenome, suggesting differences in fatty acid mobilization might be central to the attempt at protein sparing. Further, baseline miR-1973 contributed to NPB resilience, opposing its post-stress influence on physical non-resilience, suggesting time-dependent divergence of miR-1973 impact, as this miRNA has been associated with wound-healing following a thermal insult in epidermal stem cells^20^. Another small RNA influential in NPB resilience is post-stress miR-200b, canonically believed to be anti-angiogenic^35^ but with recent evidence suggesting physiological actions of this miR might in fact be pro-angiogenic during hypoxia^36^. Baseline miR-378c pushing toward NPB resilience is associated with tumor suppression/survival in gastric cancer^37^ and reduced liver cell fibrosis^38^. Three mitochondrially encoded RNAs push toward NPB resilience (baseline *ND1* and *COX1*, post-stress *ATP8*). While the interpretation of these RNAs in circulation is difficult to discern, the packaging of RNAs into mitochondria-derived EVs has been observed as part of mitochondrial transfer^39^. Finally, at the protein level, two immunoglobulin-mediated immune response proteins contribute at baseline (IGKV1D-13) and post-stress ( IGLV3-12), while baseline ST13 once again contributes to resilience (also influential in psychological and physical resilience models). Given its presence in three different outcome domain models, it appears ST13 and thus protein folding capacity^25^ is a critical factor for multiple domains of resilience.

All SHAP features pushing toward NPB non-resilience are post-stress features. Interestingly, three are polyunsaturated fatty acids (gamma-linoleic acid, docosadienoic acid, eicosatreinoic acid), suggesting altered omega-3 fatty acid metabolism. The remaining phenome feature is post-stress pro-platelet basic protein (PPBP), a precursor for chemokines including CXCL7, a known thrombo-inflammatory marker^40^. The post-stress EV-derived mRNA *HBB* also pushed toward non-resilience, potentially indicating enhanced export from erythrocyte precursor cells^41^. Finally, the post-stress protein PLOD1 is the single most influential feature of non-resilience in the NPB domain. This is striking, as baseline PLOD1 is linked to psychological non-resilience and physical resilience. Overall, the circulating levels of this ECM-related protein appear impactful in divergent ways to the multidimensional stressors of SERE.

### Circuitry of cognitive resilience (PVT)

We defined cognitive resilience based on the degree of degradation in PVT performance (sum of false starts and lapses) after SERE. Cognitively resilient individuals showed on average no degradation (+5.7%) versus an average 265.8% decline in the non-resilient class. Traditional DE/DA analysis between resilience classifications both baseline and post-stress yielded no significant (Q<0.1) features across all 3 analyzed -omes (**Figure 4A-F**). The model of cognitive resilience demonstrated only moderate predictive power (**Figure 4G**) and only 19 total features were assigned a SHAP score different from zero (**Figure 4H**, 10 push toward resilient, 9 toward non-resilient). The molecular feature classes yielding contributing SHAP values were balanced across resilient and non-resilient clusters, with five small RNAs and four proteins in each, plus one mRNA in resilient only. The small RNAs that push toward resilient are largely uncharacterized in a stress response setting. Two contributing proteins from the serum proteome relate to immunoglobulin-mediated immune response (post-stress IGLV1-51, baseline IGKV2D-30). The remaining 3 features are the post-stress protein H1-4, the baseline protein PRSS2, and the EV-derived mRNA *RPS6.* The presence of H1-4 indicates a generic stress response, as H1-4 is a histone linker protein and its release is likely indicative of cell damage. The presence of baseline PRSS2 is less straightforward, as it is a canonical serine protease whose presence in serum could link to pancreatic stress^42,43^. EV-derived *RPS6* post-stress has the strongest link to resilience. Indeed, hypoxic preconditioning in renal tubular cells followed by EV isolation and administration to rats undergoing renal injury improved injury recovery, and *RPS6* was 1/24 upregulated EV-associated transcripts^44^.

In the cognitively non-resilient cluster, both piRNAs have limited functional evidence, however piRNA-019354 (aka piRNA-34653) has been observed to be upregulated in the brains of humans with Alzheimer’s Disease, upregulated in response to hypoxia in multiple tumor types, and in RyR1+ EVs^45–47^ (skeletal muscle specific). This is a contributing feature at baseline and could suggest susceptibility to cognitive impairment. Three miRNAs pushed non-resilient, with miR-708-5p contributing to dysfunction of several cell/tissue types through the unfolded protein response effector CHOP^48–50^, miR-500a regulating redox stress regulation^24^, and miR-5189-3p operating in a cell survival program^51^. Notably, miR-708-5p and miR-5189-3p are influential at baseline and could suggest higher basal levels of stress-mitigation/survival programming that predisposes individuals to a subsequent stressor. Four proteins pushed non-resilient, with two relating to immunoglobulin-mediated immune response (IGLV2-23, IGHV1-2; both post-stress), post-stress GGT1 contributing to redox homeostasis by way of glutathione synthesis^52^, and baseline EIF4A1 facilitating translation initiation^53^.

### Exploring the phenome

Like all -omes, the phenome feature sets used in predictive models first underwent down-selection as part of the grid search process to optimize feature budgets and mitigate overfitting. For exploratory purposes only, we thus performed unadjusted t-test comparisons between resilient and non-resilient clusters to reveal potentially interesting phenomic features in each of the four outcome domains. We explored both baseline differences and pre- to post-SERE change score differences between resilience clusters. The number of nominally different phenomic features totaled 29, 24, 63 and 39 for physical, psychological, NPB, and cognitive resilience classifications, respectively. In the physical domain, DXA-derived measures suggest resilience cluster differences in FFM sparing may be linked to mobilizing stored fat for energy. Total body fat mass dropped -30% in resilient vs. -17% in non-resilient accompanied by compartmentalized differences in fat loss in the trunk (-37% vs. -23%) and legs (-21% vs. -12%). These features were accompanied by nominally different change scores in the circulation including a lesser decline in serum total testosterone (-30% vs. -46%), smaller increase in fasted serum insulin (34% vs. 79%), and lesser increases in medium (C14, 3% vs. 35%) and long (C22, 1% vs. 20%) chain FFAs. In the psychological resilience domain defined by pre- to post-SERE change in POMS total mood disturbance^54^, the resilient had lower levels of serum cortisol at baseline, a 2.2-fold greater increase in serum GH post-stress, and more leg adiposity at baseline. Between NPB clusters, baseline serum profiles of the resilient showed nominally lower levels of medium- (C14, C16, C18) and long- (C20, C22, C24) chain circulating FFAs. Differential change scores pre- to post-SERE in fasted morning serum analytes that appeared to favor resilient vs. non-resilient included the canonical stress hormone cortisol (-4.7% vs. +11.3%), a lesser increase in circulating epinephrine as an index of acute stress / sympathetic nervous system activation (32% vs. 87%), and a greater increase in luteinizing hormone which stimulates testosterone production and secretion (65% vs. 27%). In the cognitive domain, the resilient saw a 20% increase in circulating long-chain FFA (vs. -34% in non-resilient) and had a lesser reduction in NPB (-151% vs. -191%), again suggesting the more resilient more effectively mobilized FFA to promote a protein-sparing effect. Metabolomic studies conducted during stressful military trainings report similar effects^55–57^.

### Sera from resilient vs non-resilient differentially impact some cellular stress responses in vitro

In studies of primary human myotubes and cortical neurons, we tested the potential impacts of serum from resilient vs. non-resilient human participants on cellular stress responses to: (i) a nutrient deprivation protocol to mimic the severe caloric restriction in SERE; and (ii) LPS treatment as a potent pro-inflammatory stimulus. In myotube studies, serum from physically (FFM) resilient vs. non-resilient was tested. In neuron studies, serum from cognitively resilient vs. non-resilient was tested.

#### Nutrient deprived myotubes

48-hour growth media treatment induced myotube hypertrophy prior to initiating nutrient deprivation (**Supplemental Figure 2A**). No treatment reduced cell viability below control (**Supplemental Figure 2B**). For measures of myotube size and muscle protein synthesis, treating nutrient deprived primary myotubes with serum from FFM resilient individuals prevented myotube atrophy and preserved protein synthesis while treatment with FFM non-resilient serum did not prevent atrophy or preserve protein synthesis (ANOVA P ≤ 0.003, **Figure 7B-C**). Protein expression patterns varied. Treating cells with human serum resulted in expression higher than DM for phospho/pan STAT3 (ANOVA P < 0.001, **Figure 7E**), and lower than DM for p62 (ANOVA P = 0.015, **Figure 7F**). The remaining proteins measured were not different (ANOVA P ≥ 0.061, **Figure 7D, G-H**). Representative images are presented for myotube myosin heavy chain staining and immunoblotting (**Figure 7I-J**).

**Figure 7.**
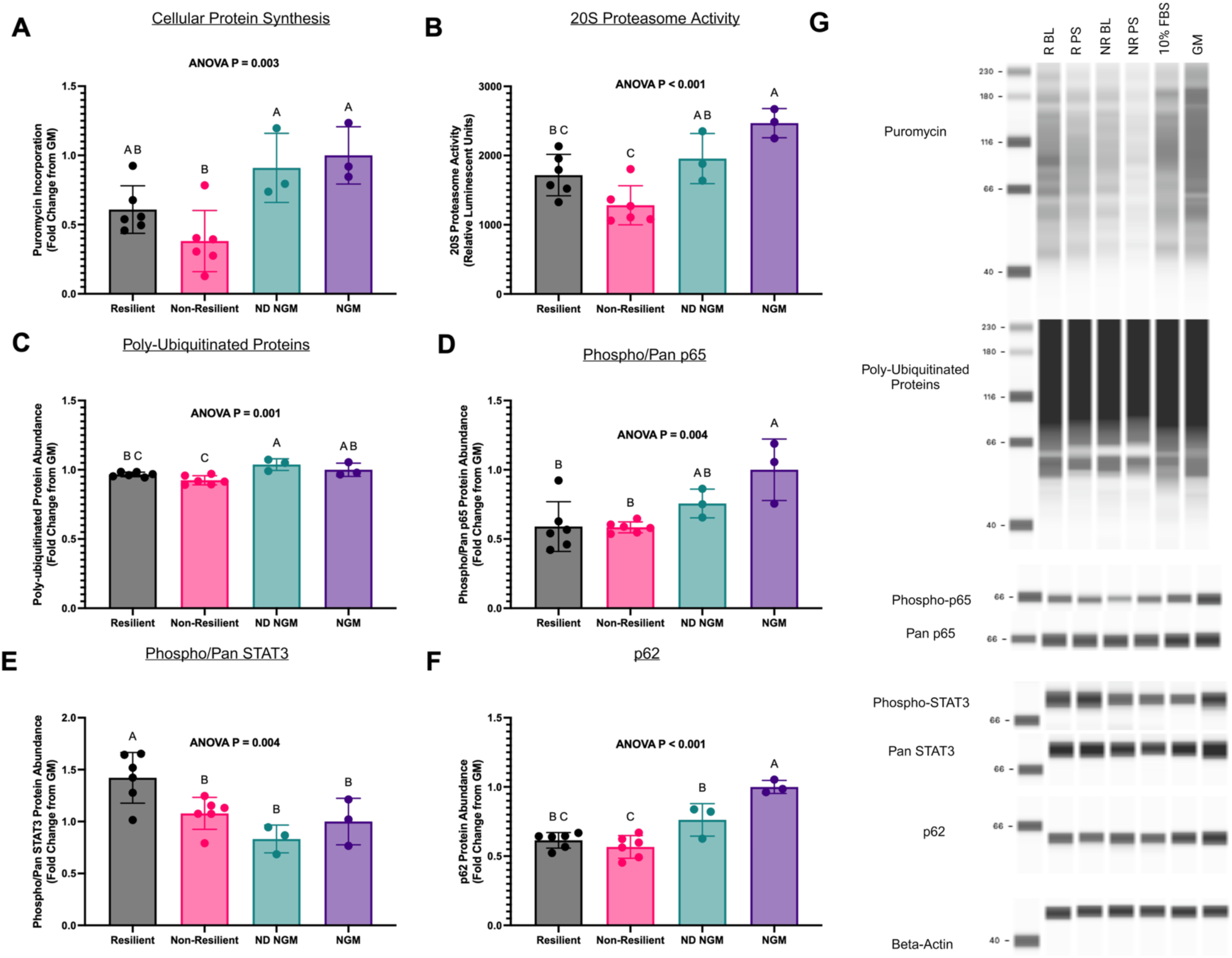
Resilient serum modestly improves protein expression indices in nutrient deprived neurons. Legend: Primary human neuron responses to nutrient deprivation. Data are presented with mean and standard deviation bar graphs with individual data points for N=6 resilient and non-resilient and N=3 ND NGM and NGM. Results for (A) protein synthesis measured via 30-minute puromycin incorporation, (B) 20S proteasome activity, (C) poly-ubiquitinated protein abundance, (D) Phosphorylated/Pan p65 protein abundance, (E) Phosphorylated/Pan STAT3 protein abundance, and (F) p62 protein abundance. All protein abundance values are normalized to beta-actin and expressed as fold change from NGM. (G) contains representative ProteinSimple Simple Western blot images. Abbreviations: NGM: neuron growth media, NGM: neuron growth media, BL: baseline, PS: post-stress.

#### Nutrient deprived neurons

No treatment reduced cell viability below control (**Supplemental Figure 2C**). Protein synthesis, 20S proteasome activity, poly-ubiquitinated proteins, phospho/pan p65, and p62 were generally lower in both human serum containing conditions as compared to controls. While subtle, treating cells with serum from cognitively resilient made the pattern of these markers (other than phospho/pan p65) more closely resemble 10% FBS and GM (**Figure 8A-D, F**). Conversely, phospho/pan STAT3 was higher in myotubes treated with resilient serum than any other condition (**Figure 8E**).

**Figure 8.**
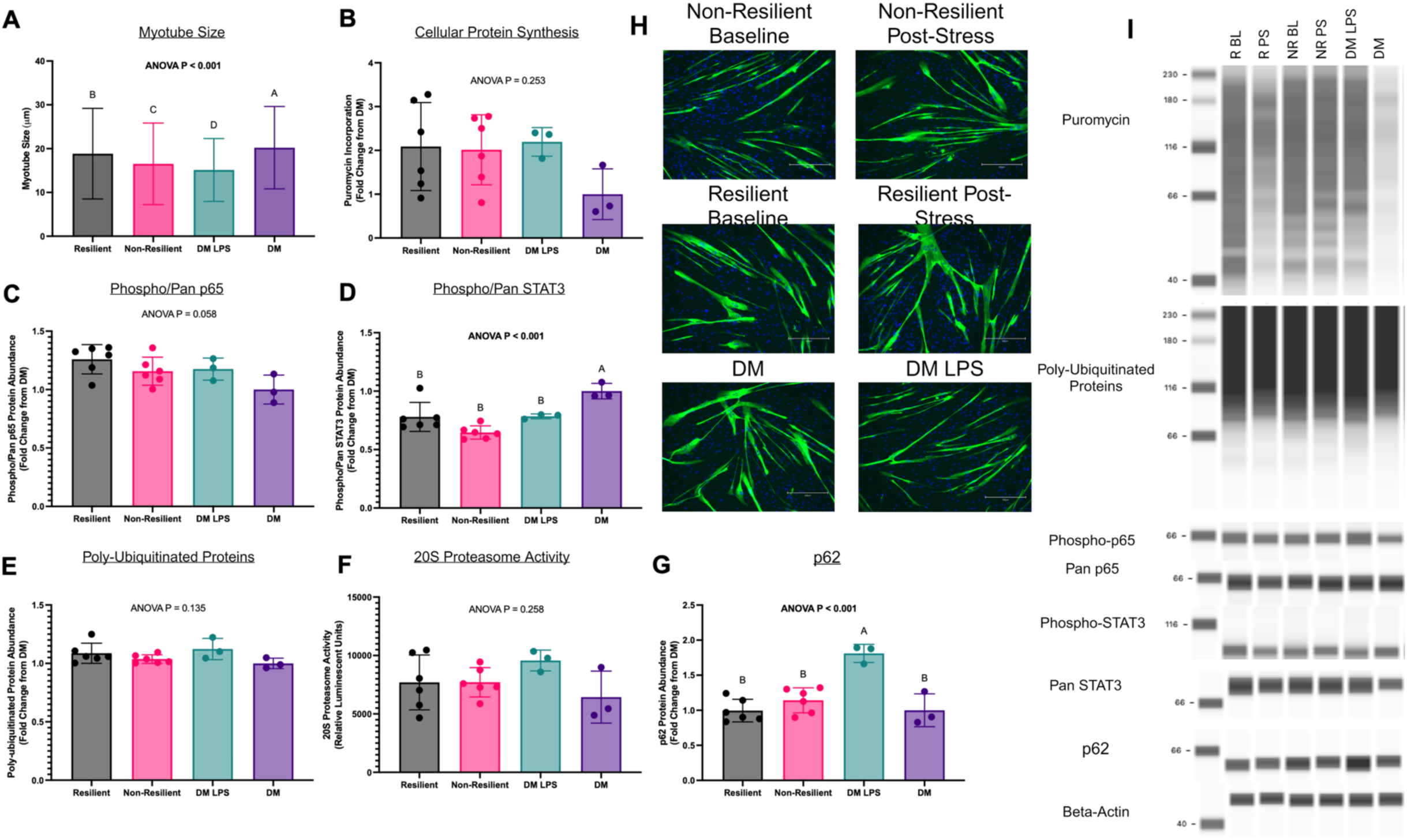
Resilient Serum Restores Myotube Size but not Protein Synthesis to Non-LPS Treated Levels in Primary Human Myotubes. Legend: Primary human myotube responses to 500 ng/mL LPS treatment. Data are presented with mean and standard deviation bar graphs with or without individual data points for N=6 Resilient and Non-Resilient and N=3 DM LPS and DM. Results for (A) myotube size for experimental treatments, (B) protein synthesis measured via 30-minute puromycin incorporation, (C) Phosphorylated/Pan p65 protein abundance, (D) Phosphorylated/Pan STAT3 protein abundance, (E) p62 protein abundance, (F) poly-ubiquitinated protein abundance, and (G) 20S proteasome activity. All protein abundance values are normalized to beta-actin and expressed as fold change from DM. (H) contains representative images of myosin heavy chain in all myotubes, and (I) contains representative ProteinSimple Simple Western blot images. Abbreviations: LPS: lipopolysaccharide, DM: differentiation media, BL: baseline, PS: post-stress.

#### LPS treated myotubes

No treatment reduced cell viability below control (**Supplemental Figure 3A**). Similar to nutrient deprivation, myotube size was spared in conditions treated with serum from FFM resilient individuals (**Figure 9A**). Interestingly, LPS treatments across all conditions nominally, but non-significantly increased cellular protein synthesis (**Figure 9B**), while autophagy appeared dampened in the DM LPS condition only as observed by accumulation of p62 (**Figure 9G**). No other effects of resilient or non-resilient serum were observed (**Figure 9C-F**).

**Figure 9.**
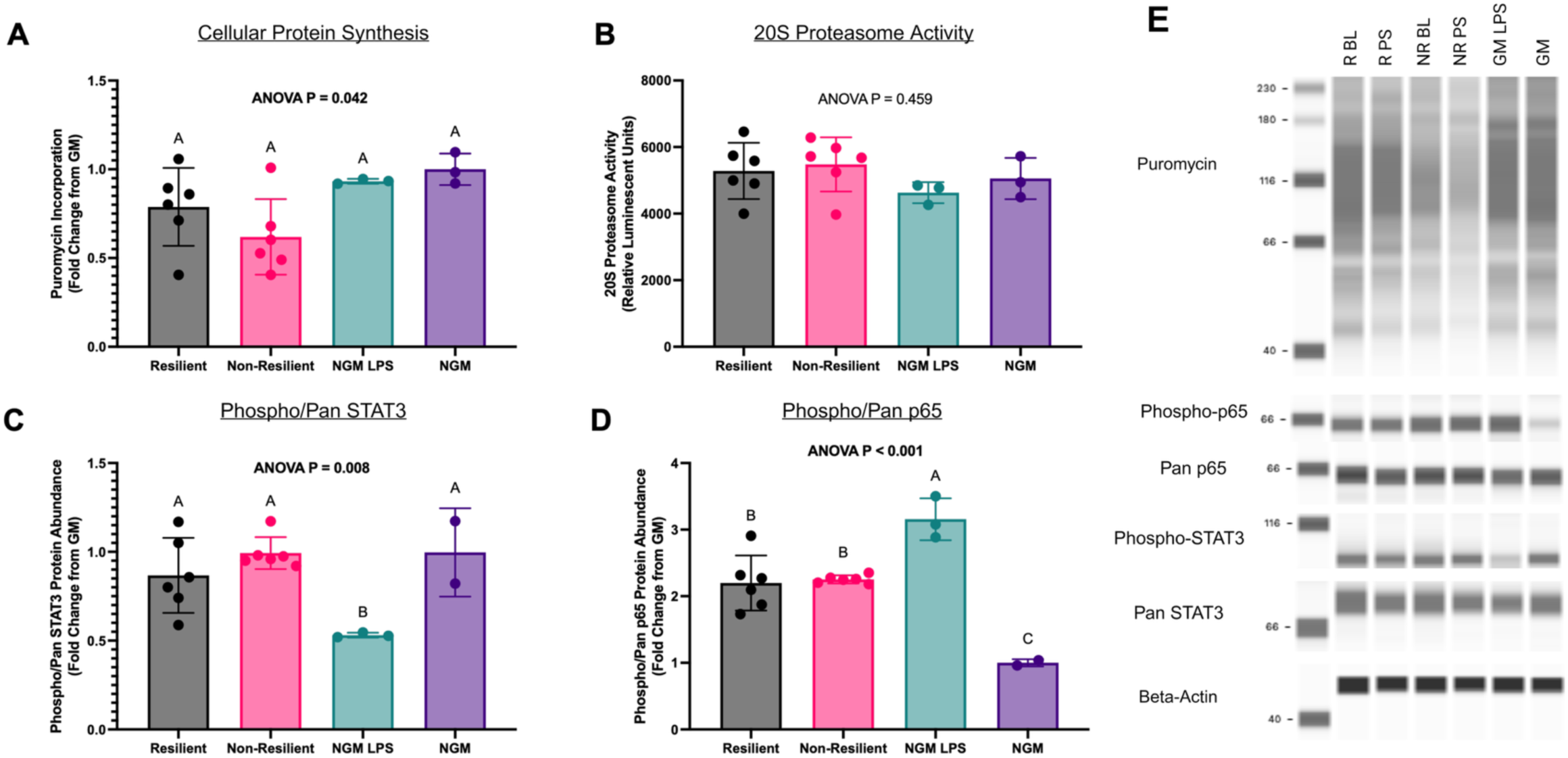
Human Serum Does Not Meaningfully Impact LPS Treated Neurons. Legend: Primary human neuron responses to LPS (1000 ng/mL) treatment. Data are presented with mean and standard deviation bar graphs with individual data points for N=6 Resilient and Non-Resilient and N=3 NGM and NGM. Results for (A) protein synthesis measured via 30-minute puromycin incorporation, (B) 20S proteasome activity, (C) Phosphorylated/Pan STAT3 protein abundance, and (D) Phosphorylated/Pan p65 protein abundance. All protein abundance values are normalized to beta-actin and expressed as fold change from NGM. (E) contains representative ProteinSimple Simple Western blot images. Abbreviations: LPS: lipopolysaccharide, NGM: neuron growth media, BL: baseline, PS: post-stress.

#### LPS treated neurons

No treatment reduced cell viability below control (**Supplemental Figure 3B**). Protein synthesis and 20S proteasome activity were not different between any group (**Figure 10A-B**), phosphorylated/pan STAT3 was reduced in the GM LPS condition compared to all others (ANOVA P = 0.008, **Figure 10C**), while phosphorylated/pan p65 was elevated in all LPS containing conditions, with human serum providing slight protection from p65 phosphorylation compared to GM LPS (ANOVA P < 0.001, **Figure 10D**).

**Figure 10.**
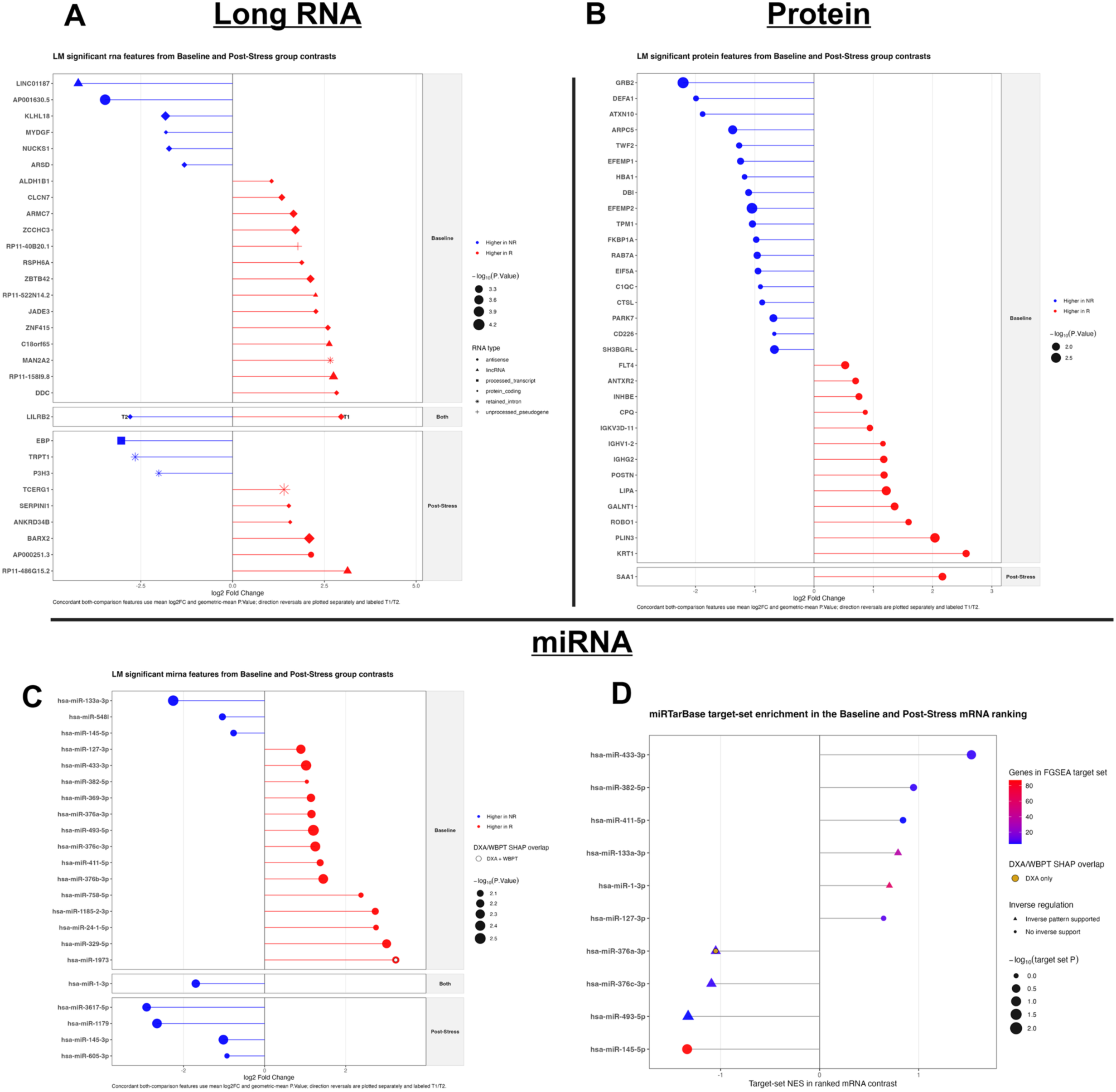
Interrogation of Pooled Serum from Cell Culture Treatments. Legend: Constituents of human serum used for in vitro experiments from physical resilient vs. physical non-resilient individuals. Lollipop graphs showing targets significant for long RNA (A, P < 0.001), Protein (B, P < 0.025), and miRNA (C, P < 0.01) where red denotes upregulation in physical resilient and blue denotes upregulation in physical non-resilient. Log_2_ Fold Change is presented on the x-axis. For long RNA and miRNA (A, C) targets only significantly different at baseline are presented in the top panel, targets significantly different between groups at baseline and post-stress are presented in the middle panel, and targets only significantly different post-stress are presented in the bottom panel. For protein (B), no targets shared differential expression, so the top panel denotes baseline differences while the bottom panel denotes post-stress differences. For long RNA, symbols presented to the right of the lollipop plots denote the type of RNA species. Symbol size represents-log10(P Value. (D) Shows results of FGSEA performed on high confidence targets (from miRTarBase) identified for each significant miRNA. Normalized enrichment score of the miRNA target subset is on the x-axis and symbol size represents-log10(P Value). Symbol color denotes the number of mRNAs used for FGSEA. Symbol shape denotes the presence (or lack thereof) of an inverse pattern between miRNA expression and its RNA targets.

#### Resilient vs. non-resilient human serum constituent analysis

To better understand differences in the FFM resilient vs. non-resilient serum comparisons for the in vitro myotube experiments, we reanalyzed the serum multiomics data only using these participant subsets of serum donors. For transcriptomics, 21 RNAs were differentially expressed between groups (DE, P < 0.001) at baseline (**Figure 10A**, 7 up in NR, 14 up in R). One long RNA was DE at both baseline and post-stress (up in resilient at baseline, up in non-resilient post-stress) while 9 were altered only post-stress. At baseline, pathways up in R were heterogenous and related to carbohydrate metabolism, G-protein-coupled receptor signaling, and transcriptional regulation. Pathways enriched in NR primarily related to cell identity and differentiation regulation (**Figure 10B**). For proteomics, 31 proteins were differentially abundant (DA, P < 0.025) between groups at baseline only (**Figure 10C**, 13 up in NR, 18 up in R) none shared regulation at baseline and post-stress, and 1 protein was DA post-stress (up in R). The protein ROBO1 was upregulated in R at baseline and survived feature down-selection in the total sample for both physical and NPB resilience. Top pathways upregulated in the NR serum primarily related to immune system, inflammation, and ECM breakdown, while top pathways upregulated in R primarily related to ECM function (**Figure 10D**). 17 miRs were DE (P < 0.01) at baseline only (**Figure 10E**, 3 up in NR, 14 up in R), 1 was DE at baseline and post-stress (up in NR), and 4 were DE post-stress only (up in NR). FGSEA performed on high confidence functional RNA targets of miRs revealed maximal upregulation for the targets of hsa-miR-433-3p in R and the targets of hsa-miR-145-5p in NR. This analysis also revealed a pattern supporting inverse regulation for hsa-miR-133a-3p and hsa-miR-1-3p in NR (e.g. miR up in NR, high confidence targets up in R) at baseline. The inverse pattern was revealed for hsa-miR-376a-3p, hsa-miR-376c-3p, and hsa-miR-493-5p in R (e.g. miR up in R, high confidence targets up in NR) at baseline. Notably, hsa-miR-376a-3p, hsa-miR-376b-3p, and hsa-miR-1179 survived feature down-selection in the total sample for physical resilience, while hsa-miR-605-3p survived down-selection for physical and NPB resilience, indicating that they were potentially meaningful predictors of these resilience domains for the full N=68 cohort.

## Discussion

This study demonstrates that multimodal machine learning can identify domain-specific biological signatures of resilience during real-world operational stress. Beyond predictive performance, these findings suggest that resilience is organized along a preparedness–plasticity continuum, with each resilience domain predicted by both baseline and adaptive/post-stress features.

The SERE protocol induced a large stress response, exhibited by overall changes in all phenotype variables on which resilience was classified. Accompanying these changes were observable molecular changes at each of the 3 measured -omes. Despite this, large inter-individual heterogeneity was observed, allowing the stratification of individuals into resilience clusters. This heterogeneity between individuals, while useful in classifying resilience status, contributes to large within group variance, leading to difficulties in discovering differences between group with traditional differential expression/abundance analyses, a phenomenon that has been previously reported^58,59^. Given such variance between individuals, it is possible that real biological differences can be masked when comparing between groups samples vs. within-subjects data where statistical power is improved and variability is limited^60,61^. Despite challenges in observing differences at the DE/DA level, all XGBOOST-derived AUC’s were moderate to excellent in their prediction of resilience. This multi-dimensional modeling approach has the benefit of leveraging inter-individual variance to down-select features such that only the most influential features predicting a given outcome are retained. Furthermore, an assigned SHAP value is given to features contributing to the XGBOOST-derived model, thus generating targets of potential future interrogation. Given the known challenges in between-subjects human experimental design, and the success of the model utilized herein, we posit that advanced machine learning models such as were used in this paper should be implemented in future human subjects multi-omics trials to bolster findings when the prediction of a stratified outcome variable is of interest.

Non-resilience in the physical domain was somewhat surprisingly linked to 5 subscales from different surveys linked to baseline perception of resilience (CD-RISC) and anger-hostility (POMS), along with post-stress depression (PHQ-9), confusion-bewilderment (POMS), and anxiety (GAD-7). Interestingly, POMS-derived TMD has been shown to associate with^62^ or have no association with^63^ FFM gain with resistance training. Despite the difference in this model and disparate findings, these studies provide some basis of a link between mood status and indices of body composition. Based on post-stress mood states, it additionally appears that physically resilient operators adopted a mood status consistent with the anger-hostility subscale, whereas non-resilient operators took on adverse affective and cognitive mood states. The baseline and post-stress protein KDM5D along with the post-stress protein LPA were also linked to physical non-resilience. KDM5D is a Y-chromosome encoded histone demethylase that is linked to androgen-receptor signaling^64^, whereas LPA has roles in vascular inflammation^65^. These are perhaps indicative of a connection between physical non-resilience and dysregulated transcriptional regulation and lipoprotein metabolism. Conversely, baseline ST13, a co-chaperone, and miRNA-3607, involved in apoptosis and TGF-β signaling, were influential features pushing toward physical resilience, demonstrating a common stress-response theme, suggesting a higher baseline preparedness for cellular stress governance. Finally, baseline PLOD1, an influential feature of psychological non-resilience was the most influential feature of physical resilience here. Given divergent influence of PLOD1 seen here, it is possible that circulating markers of collagen remodeling lead to varying regulation of resilience depending on the domain. While impossible to ascertain the tissue from which this (or any of the molecular markers) came, this could be indicative of enhanced ECM remodeling at baseline, a process known to associate with lean mass gain^66^.

Psychological non-resilience presented a picture of angiogenesis and ECM-related remodeling. Interestingly, Muhie et al. found that endothelial injury and endothelium inflammation-related pathways were a part of the blood-derived multi-omic integrated molecular signature of veterans and/or active-duty military operators presenting with post-traumatic stress disorder^67^ (PTSD). Another cross-sectional study examining military operators. This has been corroborated by another cross-sectional study where PTSD was linked to reduced ECM organization pathways and VEGF signaling in the plasma proteome^68^. While a formal pathways analysis was not performed on these targets in our sample, it appears that psychological status in military operators might be linked to ECM and/or endothelial dysfunction and remodeling. Yet another study found that first responders with PTSD presented enrichment to 5 pathways that fell under the category Structural/Extracellular Matrix^69^. A study investigating the direction of this modulation found that depressive symptoms did not associate directly with markers of ECM remodeling, however activation of the hypothalamic-pituitary-adrenal (HPA) and the sympathetic-adrenal-medullary (SAM) axes do modulate levels of matrix metalloproteinases^70^ (MMPs). Taken together, it appears there is a link between ECM and/or angiogenic programs and negative psychological states. The exact nature of this linkage is a topic warranting further research.

For the NPB domain, 3 post-stress fatty acids (FAs) were influential features of non-resilience, while 4 post-stress fatty acids were influential features of resilience. Among those influential toward resilience, eicosapentaenoic acid (EPA) has been seen to repress inflammatory cytokine production^71^ and its integration into membranes has been shown to improve muscle protein turnover^72^. Further, both arachidic and behenic acid belong to the class of very-long-chain saturated fatty acids (VLCSFA). These VLCSFAs have been prospectively associated with better cardiometabolic outcomes, lower risk of heart failure, and with overall healthy aging^73–75^. This suggests that individuals who take on a more favorable metabolic phenotype are less susceptible to decrements in NPB. All 3 of the FA species influential toward non-resilience were poly-unsaturated FAs (PUFAs). The exact interpretation of these PUFAs with NPB non-resilience is difficult to determine, however this could reflect differential metabolic usage and/or membrane-related remodeling/turnover^76,77^. Beyond the presence of these FAs, baseline ST13 was influential in NPB resilience – aligning with the psychological and physical domains – suggesting a role for enhanced protein folding in multiple domains of resilience^25^, while post-stress PLOD1 was the top influential feature of non-resilience, once again pointing to ECM-related remodeling as a feature defining resilience^78^.

Cognitive resilience and non-resilience were both influenced by 4 baseline small RNAs. In the non-resilient, these were linked to Alzheimer’s Disease (piR-19354), downstream effectors of the unfolded protein response (miR-708-5p), and cell survival programs (miR-5189-3p), creating a picture of baseline predisposition to imposed stress. The baseline small RNAs influential toward cognitive resilience are largely uncharacterized in this setting, however the proportion of small RNAs predictive of either classification at baseline indicates the importance of baseline small RNA and associated circuitry in the cognitive domain. Remaining influential features of either classification were largely post-stress, potentially highlighting the importance of basal state small RNAs vs. the plasticity of other features in cognitive resilience.

In primary myotubes generated from a young, healthy individual representative of a military population, serum from FFM resilient individuals preserved myotube size with ND and LPS exposure to DM levels whereas serum from FFM non-resilient individuals showed less of a clear effect. This effect appeared to be driven by MPS with ND, while the operative mechanism was less clear in response to LPS exposure. Collectively, it appears that some circulating factor(s) present in serum from FFM resilient individuals has a beneficial effect to myotube and putatively, muscle size, and this effect was independent of serum amount, as the same serum formulation from FFM non-resilient individuals did not exert the same effect with ND or LPS exposure. Analyses of serum constituents from the sera used in culture experiments revealed differences at the long RNA, protein, and miR levels, with most differences occurring at baseline. The clearest pattern occurred at the long RNA level, where the FFM resilient individuals showed several enriched pathways relating to ECM structure and function, while the non-resilient individuals largely showed enrichment for pathways related to inflammation and ECM breakdown. Further, canonical myomiRs hsa-miR-133a-3p and hsa-miR-1-3p^79^ were upregulated in non-resilient serum and their functional high confidence targets were upregulated in resilient serum. These miRs are typically considered anti-hypertrophic and their application in vitro has been shown to cause myotube atrophy and/or suppress hypertrophy, while hsa-miR-1 knockdown preserves myotube size in vitro^80,81^. This aligns with findings herein of reduced size protection in serum from non-resilient individuals as opposed to serum from resilient individuals. Additionally interesting is that two of the miRs upregulated in resilient serum that showed canonical target RNA suppression were hsa-miR-376a-3p and hsa-miR-376c-3p. Notably, hsa-miR-376b-3p was identified as upregulated in lean mass resilient serum but did not demonstrate canonical target suppression. Hsa-miR-376a has been shown to be elevated in myostatin knockout mice, however its transfection into myotubes does not alter myotube size^82^, while hsa-miR-376c-3p has been shown to enhance myotube size through an Atrogin-1 dependent mechanism^83^. Hsa-376b-3p has been shown to promote myogenic differentiation through a RING1 and YY1-binding protein dependent pathway^84^. Overall, the miR-376 family shows promise as a target for downstream experimentation aiming to enhance muscle outcomes to stressors.

Primary neurons showed a less promising pattern. Treatment with serum from individuals who were resilient in the cognitive and/or psychological domains slightly recapitulated the observed molecular phenotype from the control condition (GM), however the responses of both human serum conditions were largely more similar than different. These findings suggest neurons were more responsive to serum concentration than serum composition.

While the findings herein are novel and can fuel future directions, we recognize limitations. Resilience classifications were derived from exploratory clustering of multivariate response patterns and should be interpreted as pragmatic operational labels rather than definitive phenotypes. The sample size, while appropriate for feasibility testing, remains small relative to the high-dimensional feature space, increasing risk of overfitting despite rigorous approaches to conservative feature down-selection and cross-validation. Predictive feature attribution identifies conditional multivariate associations rather than causal relationships, and mechanistic interpretation therefore remains inferential. Temporal sampling was also limited to discrete measurement points, constraining resolution of dynamic regulatory processes during stress exposure. Future studies should prioritize replication in larger cohorts, harmonized benchmarking across model families, and experimental validation of candidate regulatory mechanisms. Longitudinal designs with higher temporal resolution will be particularly important for distinguishing baseline organizational constraints from adaptive regulatory engagement. If confirmed, the domain-specific and time-structured organization observed here may provide a foundation for developing targeted resilience monitoring systems and intervention strategies in operational environments.

## Methods

### Deidentified human participant cohort

We analyzed deidentified data and biospecimens collected from n=71 MARSOC Marines (age, 25 ± 2 years; height, 178 ± 7 cm; weight, 83.8 ± 9.4 kg) during uninterrupted SERE training in 2014–2015 under the parent protocol (ClinicalTrials.gov: NCT02057094). Participants provided written informed consent, and the US Army Research Institute of Environmental Medicine Institutional Review Board approved the study. For this follow-up investigation, retrospective phenomic data were integrated with prospectively generated multiomic data from banked biospecimens provided by USARIEM to IHMC. Because all data and biospecimens were deidentified, the IHMC Institutional Review Board and Air Force Research Laboratory Human Research Protection Official determined the investigation to be non-human-subjects research.

### Parent study design

Detailed protocols, participant characteristics, and primary analyses have been published^12–14^. Briefly, SERE comprises 18 days: 10 days of classroom instruction (Phase 1), 2.5 days each of survival (Phase 2), evasion (Phase 3), and captivity (Phase 4). During the observed SERE classes, participants were provided with 1 Meal, Ready-to-eat (MRE; 1,300 kcal) per day through Phases 2 and 3. Participants were active for ≥14 h/d for Phases 2 and 3, with Phase 3 requiring the carrying of a 20-30 kg ruck. Phase 4 required minimal physical activity but involved substantial psychological stress, sleep deprivation, and caloric restriction (one piece of bread, one cup of rice, and Pedialyte). Data were collected at Phase 1 onset (baseline) and immediately after Phase 4 (post-stress).

We examined the circuity of resilience across four domains: (i) cognitive (vigilance); (ii) psychological (mood); (iii) physical (fat-free mass); and (iv) net protein balance (whole-body protein turnover) following binary resilience classification of each participant. Domain-specific outcomes are described under *Phenotyping*. Resilience was classified from baseline and post-stress percentage changes, with greater outcome preservation indicating greater resilience. K-means clustering was performed without predefined resilience labels, beginning at k=2 and incrementally increasing to k=5 when visual inspection of principal component projections indicated poor cluster separation. For solutions with k>2, the clusters were mapped to binary resilient (R) or non-resilient (NR) classifications according to the direction and magnitude of phenotypic change in each cluster. Cluster formation was unsupervised whereas subsequent assignment of clusters to R or NR was phenotype-informed.

#### Phenotyping

Phenotyping collected at baseline and post-stress served as modeling inputs; detailed methods were reported previously^14^. Baseline demographics included diet history, military service and combat exposure, marital status, race, education, exercise history, and lifestyle factors. Circulating biomarkers at both timepoints included hormones (cortisol, DHEA-S, SHBG, total testosterone, GH, insulin, LH, prolactin, epinephrine, norepinephrine), growth factors/cytokines (IGF-1, NPY1, IL-6, C-reactive protein), free fatty acids and amino acids. Whole-body DXA (GE Lunar iDXA) quantified regional and total fat-free mass (FFM), fat mass and bone mass. Change in FFM indexed physical resilience. Thigh pQCT scans provided intramuscular adipose tissue, muscle and femur cross-sectional area, and muscle density. Whole-body protein flux (Q), protein synthesis (PS), protein breakdown (PB), and net protein balance (NPB) were determined from blood and urine after ingestion of [15N]-alanine (4 mg·kg-1, Cambridge Isotope Laboratories, Andover, MA). Change in NPB indexed protein-balance resilience.

Cognitive and psychological outcomes were assessed at baseline and post-stress using the Psychomotor Vigilance Test (PVT), Grammatical Reasoning Task, Profile of Mood States (POMS 2-A), Patient Health Questionnaire-9 (PHQ9) and Connor-Davidson Resilience Scale 25 (CD-RISC-25). Predictive analyses anchored to the POMS (psychological) and PVT (cognitive) due to their well-established validity, sensitivity to operational stress, and frequent use as benchmark measures in both military and cognitive performance research^85,86^. The POMS 2-A total mood disturbance score (TMD) was calculated by subtracting the vigor score from the sum of the five negative mood sub-scales; change in TMD indexed to psychological resilience. The PVT assesses visual reaction time and is sensitive to sleep deprivation and operational stress^15,87^. Trial-level responses were classified as valid (0.15-0.50 s after stimulus), false starts (<0.15 s), lapses (>0.50 s) or timeouts (no response). Change in the combined number of false starts and lapses indexed cognitive resilience.

#### Blood collection

Blood was collected after an overnight fast at baseline and immediately post-stress via antecubital venipuncture then processed for serum and plasma. Samples were banked at Pennington Biomedical Research Center, and frozen aliquots shipped overnight on dry ice to IHMC.

#### Extracellular vesicle RNA isolation and sequencing

Long- and small-RNA sequencing were performed at IHMC. Extracellular vesicles (EVs) and EV RNA were isolated from 1 mL of serum using the exoRNeasy Midi Kit (Qiagen, cat no. 77144), according to manufacturer’s instructions. The low range Quant-iT RiboGreen assay (ThermoFisher, R11490) was used to determine RNA concentration. cDNA libraries were generated from 2.5 ng RNA using NEXTFLEX Small RNA-Seq Kit V4 (NOVA-5132-41, Revvity) with 22 cycles used for PCR amplification. Library size and concentration were assessed with the D1000 High Sensitivity DNA kit using Agilent’s TapeStation 4200 instrument. cDNA library pools were sequenced at 51 x 8 x 8 using an Illumina NovaSeq X+ with 25% PhiX spike in, at 60 pM final clustering concentration. Fastq files generated using DragenBCL Convert were processed with ExceRpt^88^ to generate long RNA, microRNA (miRNA), transfer RNA (tRNA), piwiRNA (piRNA) and circular RNA (circRNA) count matrices.

#### Proteomics

Serum proteomics was performed at TGen on frozen biospecimens shipped from IHMC. For data-independent acquisition (DIA) analysis, pooled digested peptides (796 μg) were separated into 24 fractions by offline high-pH reversed-phase chromatography and analyzed by data-dependent acquisition (DDA). For each sample, 20 µL of serum was immunodepleted using High-Select TM Top14 Abundant Protein Depletion Resin (Thermo Scientific, cat: A36372). 100 µg of protein per sample was processed using the EasyPep Mini MS Sample Prep Kit (ThermoFisher Scientific, A40006) including reduction+alkylation at 95 °C for 10 min. Following peptide quantification using BCA assay, 500 ng peptides per sample were injected for MS acquisition.

DDA and DIA data were acquired using a Bruker timsTOF HT mass spectrometer coupled to an RSLCnano U3000 liquid chromatography system (ThermoFisher Scientific Compass Hystar control (Bruker)). Peptides in 3 µL of loading solvent (98% water, 2% acetonitrile, 0.1% formic acid) were directly loaded on a 25 cm C18 column (PepSep, 1.5 µm particle size, 150 µm ID) and separated by a 35 min gradient method formed by Solvent A (Water, 0.1% formic acid) and Solvent B (Acetonitrile, 0.1% formic acid) with a flowrate of 750 nL/min. Library fractions to generate a spectral library were acquired in DDA-PASEF (Parallel Accumulation-Serial Fragmentation) mode using mobility window (1/K0) between 0.7-1.3 and mass range between 100-1700 m/z. Accumulation and ramp time were kept at 100 ms with 10 PASEF ramps for a total cycle time of 1.17 seconds. Collision energy was linearly ramped from 20 eV to 65 eV for 1/K0 at 0.6 to 1/K0 at 1.60. All samples were acquired in DIA-PASEF mode using the same flowrate, gradient time and mobility range as the DDA-PASEF runs. DIA scans were acquired over a mass range of 228.4-1178.4 Da with 25 m/z wide windows. Accumulation and ramp times were kept at 120 ms and the total duty cycle was 1.13 s.

A spectral library was generated in Spectronaut v18.5 from the 24 DDA acquisitions and 8 DIA acquisitions with default settings. DIA-MS runs were converted to htrms format and searched against the generated spectral library using Spectronaut v18.5 with run-wise imputation and cross-run normalization disabled. Precursors and proteins were filtered at 1% FDR. MS1 and MS2 intensities, retention time, gradient length, and mass accuracy were evaluated across samples. Runs exceeding ±3 SD from the mean for any measure were reinjected and excluded if reinjection failed.

#### Differential Expression/Abundance Analyses

RNA, small RNA, and protein expression/abundance were compared between resilient and non-resilient individuals for each resilience domain. Serum long-RNA and miRNA count matrices were analyzed with a repeated-measures limma-voom workflow. Samples were aligned to metadata by identifier, retaining baseline and post-stress observations with complete group and timepoint annotations. Final samples for RNA and small RNA differential expression analysis were N = 53 for cognitive (28 R, 25 NR), psychological (31 R, 22 NR), and whole-body protein turnover (30 R, 23 NR); and N = 57 for lean mass (14 R, 43 NR). Final samples sizes for protein differential abundance analyses were N = 59 for cognitive (31 R, 28 NR) and psychological (38 R, 21 NR), and N = 54 for lean mass (15 R, 49 NR) and whole-body protein turnover (30 R, 24 NR).

For RNA and small RNA differential expression analyses, count-like inputs were rounded to integers prior to edgeR processing. Low-expression filtering was then applied using a data-driven logCPM threshold (log_2_(10/M + 2/L)), retaining features expressed above threshold in at least the minimum group-by-time cell size. Duplicate symbols were collapsed by retaining the entry with the greatest total count. Following TMM normalization and limma-voom transformation, within-participant correlation was estimated using duplicateCorrelation, and moderated linear models were fit with limma.

A four-cell group-by-time design matrix (NR baseline, NR post-stress, R baseline, R post-stress) estimated within-group changes, between-group differences at each timepoint, overall group and time effects, and the group-by-time interaction. For each contrast, log_2_ fold-change, moderated t statistic, raw P value, and Benjamini-Hochberg false-discovery rate (Q) were reported. Differential expression (DE) was defined as Q<0.1.

For protein differential abundance analyses, proteomic abundances were aligned to meta data, and zeroes treated as missing. Each sample was normalized by its total observed protein abundance, and proteins with ≥30% missingness were excluded. Retained values were log_2_ transformed, and remaining missing values were imputed using impute.MinProb. Differential abundance was analyzed with limma using the four-cell repeated-measures design described above, with subject ID modeled through duplicateCorrelation. Tables reported log_2_ fold change, moderated t statistics, unadjusted P values, and Benjamini-Hochberg false-discovery rate (Q). Differential abundance (DA) was defined as Q<0.1.

Gene-set enrichment analysis was performed using fgsea on ranked results from the full-model baseline R-versus-NR and overall R-versus-NR contrasts. Only protein-coding RNAs were included. Duplicate gene or protein identifiers were collapsed by retaining the entry with the largest absolute moderated *t* statistic, with unadjusted *P* value and effect size as tie-breakers. Ranked vectors were tested against MSigDB KEGG Legacy (C2:CP:KEGG_LEGACY) and Reactome (C2:CP:REACTOME) gene sets containing 10–500 genes. Positive normalized enrichment scores indicated enrichment, whereas negative scores indicated depletion. Outputs were ordered by nominal *P* value, FDR, and absolute normalized enrichment score for visualization.

miRNAs meeting a loosened significance criteria (P<0.01) were matched to high-confidence human targets in miRTarBase and further restricted to functionally supported, protein coding mRNAs. To determine whether predicted miRNA effects were reflected in measured mRNA profiles, each miRNAs curated targets were treated as a gene set and tested by fgsea against ranked mRNA DE results from the corresponding baseline or overall R vs. NR contrast. Gene-set size boundaries were set to min = 5 and max = 5000. Enrichment results were merged with miRNA DE results. Inverse regulation was considered supported when miRNA and target set enrichment directions opposed each other: e.g. a miRNA higher in R with a negative target set NES or vice versa.

For each contrast, the union of functional, high-confidence targets of miRNAs with unadjusted P<0.01 was intersected with the protein coding mRNA background retained after duplicate symbol collapse. Pathway overrepresentation against MSigDB KEGG Legacy and Reactome gene sets containing ≥10 genes was tested using Fisher’s exact tests. Outputs included overlap counts, target-union and pathway overlap fractions, odds ratios, unadjusted P values, and Benjamini-Hochberg adjusted false-discovery rates (Q). Pathways were ordered by nominal P value for visualization. Pathways were manually checked and scrubbed to remove primarily cancer-related pathways.

#### Molecular feature filtering

Multi-omics data were generated from circulating proteomics and EV–derived transcriptomics including EV long RNA (protein-coding transcripts), miRNA (miR), piRNA, and circRNA. Feature-by-sample matrices were imported, and identifiers were harmonized across modalities by removing formatting artifacts and standardizing subject–timepoint labels. Initial feature counts included 1,545 proteins, 19,047 EV long RNA transcripts, 1,952 miRs, 2,016 piRNAs, and 2,195 circRNAs.

Low-expression RNA features were filtered using edgeR. Count matrices were converted to DGEList objects and filtered with filterByExpr using timepoint as the grouping variable, retaining features sufficiently expressed in at least one condition. This yielded 17,392 EV long RNA transcripts, 566 miRNAs, 336 piRNAs, and 49 circRNAs. RNA data were then trimmed mean of M-values (TMM) normalization and transformed to log₂ counts per million (logCPM) with a prior count of one to stabilize variance.

Protein abundances were log₂-transformed after adding a small pseudocount to reduce skewness and approximate normality, and missing values were replaced with the feature-wise median across samples. Zero-variance features were removed leaving 1,544 proteins. All molecular datasets were subsequently standardized by feature-level z-score normalization, with zero-variance features excluded before scaling to ensure numerical stability.

Each modality was separated into baseline and post-stress subject-by-feature matrices, with modality-specific prefixes added to feature names. Modalities were integrated by retaining only participants represented across all platforms, ensuring complete molecular data. Resulting matrices were then generated by column-wise concatenation, yielding approximately 19,887 molecular predictors per subject per timepoint.

Phenomic data were processed separately by timepoint using directly measured baseline and post-stress variables; derived change scores were excluded. Variables with >30% missingness were removed. Categorical variables were cleaned and one-hot encoded using full-rank parameterization, whereas missing numeric values were median imputed. Near-zero-variance predictors and highly correlated variables (Pearson’s R>0.90) were removed to reduce redundancy and improve stability. Remaining features were z-score normalized. The final phenomic datasets consisted of 203 baseline and 166 post-stress across 71 participants.

#### Sample size

After accounting for biospecimen availability and quality control, including exclusion of hemolyzed serum and failed -omics data, maximum participant sample size was n = 68. Molecular multi-omics included 17,392 EV long RNAs, 566 miRs, 336 piRNAs, 49 circRNAs, and 1,544 proteins, while phenomics included 203 baseline and 166 post-stress features. Thus, the feature-to-sample ratio far exceeded conventional modeling guidelines, indicative of a high-dimensional (p ≫ n) setting associated with increased risk of overfitting, model instability, and reduced generalizability^89–91^. Complete-case integration produced resilience domain-specific modeling samples of 68 participants for physical, 63 for psychological, 58 for NPB, and 63 for cognitive resilience.

#### Feature selection and dimensionality optimization

To mitigate instability in this high-dimensional setting (p ≫ n) and ensure balanced representation across biological domains, feature dimensionality was reduced using a two-stage filtering procedure applied exclusively within training data partitions^90,91^. Molecular features were first grouped by modality (proteome, EV long RNA, miRNA, piRNA, and circRNA) and ranked by sample variance within the training data to perform unsupervised pre-filtering. A modality-balanced quota system was then applied to select the highest variance individual predictors while preserving representation across feature classes, thereby preventing high-dimensional modalities from dominating feature selection. This approach addresses known challenges in multi-omics integration, where disproportionate feature counts can bias statistical filtering and reduce interpretability^92^.

Within the variance-filtered subset, predictors were ranked using univariate receiver operating characteristic area under the curve (AUC) computed within the training data, and the highest-ranking features were retained for modeling. Phenomic variables were filtered analogously, with variance-based ranking followed by univariate AUC-based selection. To ensure comparability across modeling approaches and prevent dimensionality-driven performance artifacts, feature budgets for molecular and phenomic predictors were optimized via grid search across predefined ranges of candidate feature counts. The grid search refers to hyper parameter tuning, or a systematic evaluation of all combinations of predefined molecular and phenomic feature counts within the specified ranges, allowing identification of the feature budget that maximized predictive performance under cross-validation. Each candidate configuration was evaluated using cross-validation, and the optimal feature budget was selected based on maximal mean cross-validated AUC. Feature selection was performed independently within each training fold to prevent information leakage^93^. Notably, maximal AUC observations vary from grid search to full model implementation due to the five-fold cross-validation framework that was applied in the full model (described below).

#### Extreme Gradient Boosting implementation

Extreme Gradient Boosting (XGBoost) models were used as the primary classification framework. Predictor matrices corresponding to baseline and post-stress were concatenated to allow simultaneous modeling of pre-stress and post-stress features. Model evaluation employed stratified five-fold cross-validation. Within each fold, class imbalance was addressed using the Synthetic Minority Over-sampling Technique (SMOTE; k = 3), applied exclusively to the training data. Hyperparameters were tuned using grid search across combinations of maximum tree depth (3–5), learning rate (η = 0.01–0.05), subsampling fraction (0.7–0.8), and column subsampling fraction (0.6–0.7). To determine the optimal number of boosting iterations, model training was monitored using the held-out validation fold with early stopping (patience = 30 rounds) based on validation AUC, with a maximum of 1,000 boosting rounds permitted. Final predictions were generated for each held-out fold and aggregated to produce out-of-fold predictions for the full dataset. Model performance was summarized as mean ± standard deviation AUC across folds, with ensemble performance derived from pooled out-of-fold predictions.

#### Cross-validation protocol

All models were evaluated using stratified five-fold cross-validation, with feature selection, scaling, and class balancing performed within each training fold to prevent information leakage. Given the limited sample size and high dimensionality of the data, conservative early stopping criteria and repeated evaluation across folds were used to reduce the risk of overfitting and improve model stability.

#### Performance metrics

Model performance was evaluated using the AUC, reported as mean ± standard deviation across cross-validation folds. Ensemble AUC estimates were calculated using pooled out-of-fold predictions, and receiver operating characteristic curves were generated using the pROC framework.

#### Feature attribution analysis

Feature importance was quantified using SHapley Additive exPlanations (SHAP), computed on held-out data within each cross-validation fold to estimate feature contribution magnitude and direction. Mean absolute SHAP values were aggregated across folds to generate global importance rankings. To assess feature stability, the frequency with which each feature appeared among the top-ranked predictors across folds was calculated. A stability-weighted SHAP score was then computed by multiplying mean absolute SHAP values by fold-level selection frequency, prioritizing features that demonstrated both strong and consistent predictive contributions. Final feature rankings were based on this stability-weighted SHAP metric.

#### Statistical software and reproducibility

All analyses were performed in R. Molecular expression filtering and TMM normalization were conducted using edgeR. Machine learning analyses were implemented using Extreme Gradient Boosting (XGBoost) via the xgboost package, with model training, cross-validation, and preprocessing supported by the caret framework. Receiver operating characteristic analyses used the pROC package. Class imbalance within training data was addressed using the Synthetic Minority Over-sampling Technique (SMOTE) through the smotefamily package. Data wrangling and preprocessing were conducted using dplyr and tidyr, and matrix operations were supported using the abind package. Visualizations were generated using ggplot2.

Custom scripts ensured that feature filtering, scaling, selection, and model training occurred within training folds to prevent information leakage. Hyperparameter tuning and model evaluation were conducted under cross-validation frameworks, with random seeds set to ensure reproducibility. All code used for data preprocessing, feature selection, model training, and evaluation will be made publicly available upon publication in a version-controlled repository.

#### Primary Myoblast Cell Culture and Experimentation

Muscle progenitor cells were isolated from a healthy 28-year-old male. Approximately 50 mg of muscle was minced, digested with collagenase/dispase, pre-plated to remove fibroblasts, and cultured on Primaria culture plates at 37°C with 5% CO_2_. Myoblasts were grown in growth media (GM; F10 base media containing 20% FBS, 5 ng/mL fibroblast growth factor, 100 U/mL penicillin, 100 μg/mL streptomycin, and 500 μg/mL gentamicin) using 12 well plates. At ∼75% confluence, myoblasts were differentiated for 5 days in differentiation media (DM; DMEM containing 2% horse serum, 100 U/mL penicillin, 100 μg/mL streptomycin, and 500 μg/mL gentamicin) induce formation of multinucleated myotubes. Myotubes were then treated with human serum from resilient or non-resilient individuals under nutrient deprivation (ND) or lipopolysaccharide exposure (LPS, 500 ng/mL).

For ND experiments, differentiated myotubes were returned to GM for 48 h to induce hypertrophy. ND was modeled using a low glucose, amino acid-free DMEM media supplemented with a 0.2x amino acid solution (ND Media; Catalog no. 11130051, Thermo Fisher Scientific, Waltham, MA, USA). Myotubes were treated with the following media formulations for 24 hours: 1) ND Media + 5% Resilient baseline serum, 2) ND Media + 5% Resilient post-stress serum, 3) ND Media + 5% Non-Resilient baseline serum, 4) ND Media + 5% Resilient post-stress serum, 5) ND Media + 2% Horse Serum (ND DM), 6) DM.

For inflammation experiments, differentiated myotubes underwent 48 h of GM treatment to induce hypertrophy followed by 24 hours in the following media formulations: 1) Serum Free DM + 5% Resilient baseline serum + 500 ng/mL lipopolysaccharide (LPS), 2) Serum Free DM + 5% Resilient post-stress serum + 500 ng/mL LPS, 3) Serum Free DM + 5% Non-Resilient baseline serum + 500 ng/mL LPS, 4) Serum Free DM + 5% Non-Resilient post-stress serum + 500 ng/mL LPS, 5) DM + 500 ng/mL LPS (DM LPS), 6) DM.

Participants with available serum with the greatest FFM preservation or loss were selected as resilient or non-resilient serum donors, respectively. N=6 participants per group were used for baseline and post-stress timepoint. Equal serum volumes were pooled within each group and timepoint and added to treatment media at 5%. Before collection, myotubes were pulse labeled with 1 μM puromycin (Cat no. 227420100, Thermo Fisher Scientific) for 30 minutes then lysed in 75 µL RIPA buffer with protease and phosphatase inhibitors. Lysates were vortexed and triturated before protein abundance analysis.

#### Myotube Staining for Size Quantification

Separate cells were cultured in 48-well plates for myotube size assessment (n = 6 for resilient/non-resilient treatments, N=3 for controls). Cells were fixed in ice-cold methanol at -20°C for 10 minutes, rinsed in PBS, and blocked for 1 h in PBS containing 1% BSA and 5% goat serum with orbital shaking (300 RPM). Cells were then incubated for 3 hours with anti-sarcomeric myosin (1:50; Cat no. MF 20-s, Developmental Studies Hybridoma Bank, Iowa City, IA, USA), followed by a 2 h incubation with a goat anti-mouse IgG2b secondary antibody conjugated to AF488 (1:250; Cat no. A21141, Thermo Fisher Scientific). Nuclei were stained with DAPI (1:10,000 Cat no. D1306, Thermo Fisher Scientific) for 10 minutes. PBS washes were performed between steps, and 1:1 PBS/glycerol was added before imaging. Cells were imaged at x10 and analyzed using ImageJ. After applying a conversion factor of 0.619 μm/pixel, each myotube was measured at both ends and the center using the straight-line tool; the three measurements were averaged to determine myotube diameter.

#### Primary Neuron Cell Culture and Experimentation

Primary neurons were purchased from Neuromics (Cat no. HNC001, Neuromics, Edina, MN, USA), and maintained in proprietary neuron growth media containing 10% serum (NGM, Cat no. HNM001, Neuromics). Cells were cultured on AlphaBioCoat pre-coated 12-well plates (Cat no. AC001-12, Neuromics) or collagen-coated 48 well plates (Cat no. 125-50, Millipore Sigma, Burlington, MA, USA). After 5 days in NGM, neurons were exposed to ND or LPS (1000 ng/mL) in the presence of serum from resilient or non-resilient participants.

Because the NGM was a proprietary formulation, ND treatment was induced using the medium described for myotubes. Neurons were treated for 24 h in the following formulations: 1) ND Media + 5% Resilient baseline serum, 2) ND Media + 5% Resilient post-stress serum, 3) ND Media + 5% Non-Resilient baseline serum, 4) ND Media + 5% Resilient post-stress serum, 5) ND Media + 10% FBS (ND NGM), 6) NGM.

For inflammatory experiments, neurons were treated for 24 h in the following formulations: 1) Serum Free NGM + 5% Resilient baseline serum + 1000 ng/mL LPS, 2) Serum Free NGM + 5% Resilient post-stres serum + 1000 ng/mL LPS, 3) Serum Free NGM + 5% Non-Resilient baseline serum + 1000 ng/mL LPS, 4) Serum Free NGM + 5% Non-Resilient post-stress serum + 1000 ng/mL LPS, 5) NGM + 1000 ng/mL LPS (NGM LPS), 6) NGM.

Participants with available serum with the lowest TMD or fewest PVT false starts/lapses were selected as resilient serum donors, respectively. Those with available serum with the highest corresponding values were selected as non-resilient donors. N=6 participants were selected for each condition and timepoint variation, with the same donors used baseline and post-stress. Equal serum volumes were polled within each group and timepoint and added to treatment media at 5%.

Following the experimental protocol above, neurons were pulse labeled with 1 µM puromycin (Cat no. 227420100, Thermo Fisher Scientific) and processed as described above.

#### Cell Viability

Myotube and neuronal viability was determined using the Calcein AM cell viability assay kit (Cat no. 30026, Biotium Inc., Fremont, CA, USA) according to manufacturer’s instructions. Briefly, cells were incubated with 2 μm Calcein AM in PBS at 37°C for ≥10 minutes. Three x4 images were taken from 3 unique fields of view in each well and converted to binary in ImageJ. Calcein-positive pixels were quantified using the histogram function as an index of viable cell abundance.

#### Immunoblotting and 20S Proteasome Activity

Protein concentrations were measured using a microBCA assay (Cat no. 23235, Thermo Fisher Scientific). Protein abundance was measured with the automated JESS 12-230 kDa capillary electrophoresis system (ProteinSimple, Bio-Techne, San Jose, CA, USA) using 1.0 μg of protein per sample according to manufacturer’s protocol. Antibodies and are listed in **Supplemental Table 1**. Compass software (ProteinSimple) quantified band areas from the “High Dynamic Range” image generated by the software with the “Dropped Lines” algorithm. Values were normalized to β-actin. Nonphosphorylated targets, were expressed relative to the corresponding control (DM for myotubes, NGM for neurons), set to 1.0. For full lane blots (poly-ubiquitinated proteins and puromycin), images were exported to ImageJ for densitometry and normalized to β-actin.

Chymotrypsin-like 20S proteasome activity was measured with the Proteasome-Glo assay (Promega Corporation, Madison, WI, USA) according to manufacturer’s instructions. Samples (25 μL), diluted 1:10 in DiH_2_O, were combined 1:1 with working reagent in white 96-well plates. Four blanks contained 25 μL DiH_2_O and working reagent. Plates were light protected and orbitally shaken at 300 RPM for 15 min before luminescence measurement (BMG LABTECH). Values were blank corrected and normalized to microBCA-derived protein concentration before being dilution corrected. Baseline and post-stress measures within each resilience classification were pooled for analysis, yielding four groups per comparison.

#### Cell culture statistics

Data were analyzed in GraphPad Prism (v11.0.2). Normality was assessed using Shapiro-Wilk tests, followed by one-way ANOVAs or Kruskal-Wallis tests as appropriate. Tukey’s post hoc tests (ANOVA) or Dunn’s multiple comparisons test (Kruskal-Wallis) were used to determine pairwise differences if the ANOVA was significant. Statistical significance was established as P < 0.05, and all data are expressed as mean and standard deviation with individual data points shown for all data except for myotube size.

#### Serum Constituent Analysis

To investigate the differential effects of resilient (R) and non-resilient (NR) serum on myotubes, RNA, miRNA, and protein abundance were compared between the N=6 donors per group. Comparisons were performed using baseline measurements and measurements pooled across timepoints.

Serum long-RNA and miRNA count matrices were analyzed with a repeated-measures limma-voom workflow. Samples were aligned to metadata by identifier, retaining baseline and post-stress observations with complete group and timepoint annotations (24 samples from 12 participants: 6 R, 6 NR, each measured twice).

Count-like inputs were rounded to integers prior to edgeR processing. Low-expression filtering was then applied using a data-driven logCPM threshold (log_2_(10/M + 2/L)), retaining features expressed above threshold in at least the minimum group-by-time cell size. Duplicate symbols were collapsed by retaining the entry with the greatest total count. Following TMM normalization and limma-voom transformation, within-participant correlation was estimated using duplicateCorrelation, and moderated linear models were fit with limma.

A four-cell group-by-time design matrix (NR baseline, NR post-stress, R baseline, R post-stress) estimated within-group changes, between-group differences at each timepoint, overall group and time effects, and the group-by-time interaction. The overall group contrast was defined as ((R_baseline + R_post-stress)/2) - ((NR_baseline + NR_post-stress)/2). Baseline and post-stress R vs. NR contrast sfrom the full 2×2 model were used for downstream pathway analysis. For each contrast, log_2_ fold-change, moderated t statistic, and raw P value were reported. Given the highly exploratory analysis and small sample size, differential expression (DE) was defined as P<0.001 for RNAs and P<0.01 for miRNAs.

Proteomic abundances were aligned to meta data, and zeroes treated as missing. Each sample was normalized by its total observed protein abundance, and proteins with ≥30% missingness were excluded. Retained values were log_2_ transformed, and remaining missing values were imputed using impute.MinProb. Differential abundance was analyzed with limma using the four-cell repeated-measures design described above, with subject ID modeled through duplicateCorrelation. Downstream analyses used the full model baseline and post-stress R vs. NR contrast. Tables reported log_2_ fold change, moderated t statistics, and unadjusted P values. Given the highly exploratory analysis and small sample, differential abundance (DA) was defined as P<0.025. Notably, different significance thresholds were set for RNA, miRNA, and protein to maximize visual presentation of top differential features between resilient and non-resilient serum. As detailed below, this P value threshold did not influence the performance of pathways analysis.

Gene-set enrichment analysis was performed using fgsea on ranked results from the full-model baseline R-versus-NR and overall R-versus-NR contrasts. Only protein-coding RNAs were included. Duplicate gene or protein identifiers were collapsed by retaining the entry with the largest absolute moderated *t* statistic, with unadjusted *P* value and effect size as tie-breakers. Ranked vectors were tested against MSigDB KEGG Legacy (C2:CP:KEGG_LEGACY) and Reactome (C2:CP:REACTOME) gene sets containing 10–500 genes. Positive normalized enrichment scores indicated enrichment in R, whereas negative scores indicated enrichment in NR. Outputs were ordered by nominal *P* value, FDR, and absolute normalized enrichment score for visualization.

miRNAs were matched to high-confidence human targets in miRTarBase and further restricted to functionally supported, protein coding mRNAs. To determine whether predicted miRNA effects were reflected in measured mRNA profiles, each miRNAs curated targets were treated as a gene set and tested by fgsea against ranked mRNA DE results from the corresponding baseline or overall R vs. NR contrast. Gene-set size boundaries were set to min = 5 and max = 5000. Enrichment results were merged with miRNA DE results. Inverse regulation was considered supported when miRNA and target set enrichment directions opposed each other: e.g. a miRNA higher in R with a negative target set NES or vice versa.

For each contrast, the union of functional, high-confidence targets of miRNAs with unadjusted P<0.01 was intersected with the protein coding mRNA background retained after duplicate symbol collapse. Pathway overrepresentation against MSigDB KEGG Legacy and Reactome gene sets containing ≥10 genes was tested using Fisher’s exact tests. Outputs included overlap counts, target-union and pathway overlap fractions, odds ratios, unadjusted P values, and Benjamini-Hochberg adjusted P values. Pathways were ordered by nominal P value for visualization. Figures present baseline contrasts because most DE/DA occurred at baseline rather than in the overall group comparison. Finally, features retained through predictive-model down-selection (detailed in “*Feature selection and dimensionality optimization”)* were cross referenced against RNAs, miRNAs, and proteins DE or DA in serum used for in vitro experiments.

## DISCLAIMER

The opinions or assertions contained herein are the private views of the authors and are not to be construed as official or reflecting the views of the United States Army or the Department of War. Any citations of commercial organizations and trade names in this report do not constitute an official Department of the Army endorsement or approval of the products or services of these organizations.

## Data Availability Statement

The datasets generated analyzed as part of the current study are available from the corresponding author on reasonable request.

## Author Contributions

ZAG, GRC, AAF, HL, LM, JR, MOS, SMP, and MMB conceived and designed the study. ZAG, PP, KM, KG, GRC, AAF, HL, LM, JR, MOS, SMP, JSM, JAS, KM, and MMB contributed to study implementation and project oversight. JAS, JSM, ZAG, EAC, KGM, MNM, RS, PP, KM, SCB, KV, AK, KG, JMM contributed to data processing and analysis. JMM completed all cell culture and downstream assays/analyses. JAS, JSM, ZAG, EAC, AAF, KG, HL, LM, JR, SMP, and MMB contributed interpretation and critical domain expertise. JAS, JSM, and JMM drafted the manuscript. All authors reviewed, edited, and approved the final manuscript.

---

**Supplemental Figure 1. Feature budget optimization across molecular and phenomic inputs for resilience prediction.** Heatmaps depict cross-validated area under the receiver operating characteristic (ROC) area under the curve (AUC) for Extreme Gradient Boosting (XGBoost) models across varying combinations of molecular and phenomic feature counts for (A) physical, (B) psychological, (C) net protein balance, and (D) cognitive resilience classification models. The x-axis represents the number of molecular features selected (50-1000), and the y-axis represents the number of phenomic features included (10-50). Each cell displays the mean cross-validated AUC for the corresponding feature combination.

**Supplemental Figure 2. Nutrient Deprivation Cell Viability and Representative Culture Images.** GM treatment, cell viability, and representative culture images. Data are presented with mean and standard deviation bar graphs with individual data points. Results for (A) GM vs. DM myotube size, (B) myotube cell viability, (C) neuron cell viability, (D) representative images of Calcein-AM stained moytubes, (E) representative images of Calcein-AM stained neurons, (F) representative brightfield images of primary human neurons, and (G) representative brightfield images of primary human neurons.

**Supplemental Figure 3. LPS Treatment Cell Viability and Representative Culture Images**. GM treatment, cell viability, and representative culture images. Data are presented with mean and standard deviation bar graphs with individual data points. Results for (A) myotube cell viability, (B) neuron cell viability, (C) representative images of Calcein-AM stained moytubes, (D) representative images of Calcein-AM stained neurons, (E) representative brightfield images of primary human neurons, and (F) representative brightfield images of primary human neurons.

**Supplemental Table 1.**
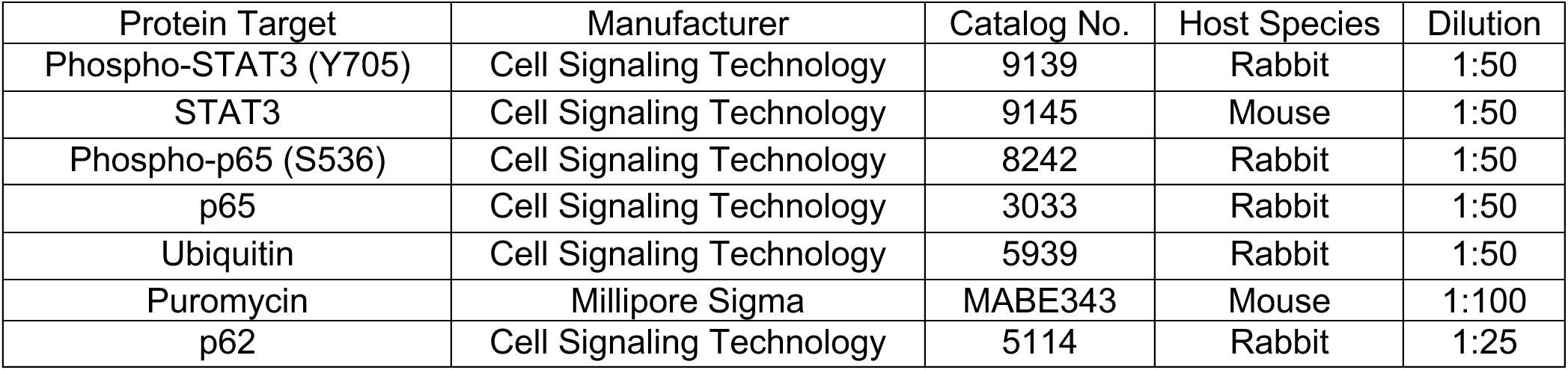
Antibodies used for simple western immunoblotting. Caption: Antibodies used for Simple Western Immunoblotting. Abbreviations: Phospho: phosphorylated, STAT3: Signal Transducer and Activator of Transcription 3.

| Protein Target | Manufacturer | Catalog No. | Host Species | Dilution |
|---|---|---|---|---|
| Phospho-STAT3 (Y705) | Cell Signaling Technology | 9139 | Rabbit | 1:50 |
| STAT3 | Cell Signaling Technology | 9145 | Mouse | 1:50 |
| Phospho-p65 (S536) | Cell Signaling Technology | 8242 | Rabbit | 1:50 |
| p65 | Cell Signaling Technology | 3033 | Rabbit | 1:50 |
| Ubiquitin | Cell Signaling Technology | 5939 | Rabbit | 1:50 |
| Puromycin | Millipore Sigma | MABE343 | Mouse | 1:100 |
| p62 | Cell Signaling Technology | 5114 | Rabbit | 1:25 |

