## Supplementary figures and images for "Toward understanding the biocircuitry of resilience heterogeneity among military operators undergoing extreme multidimensional stressors"

### Supplemental Figure 1

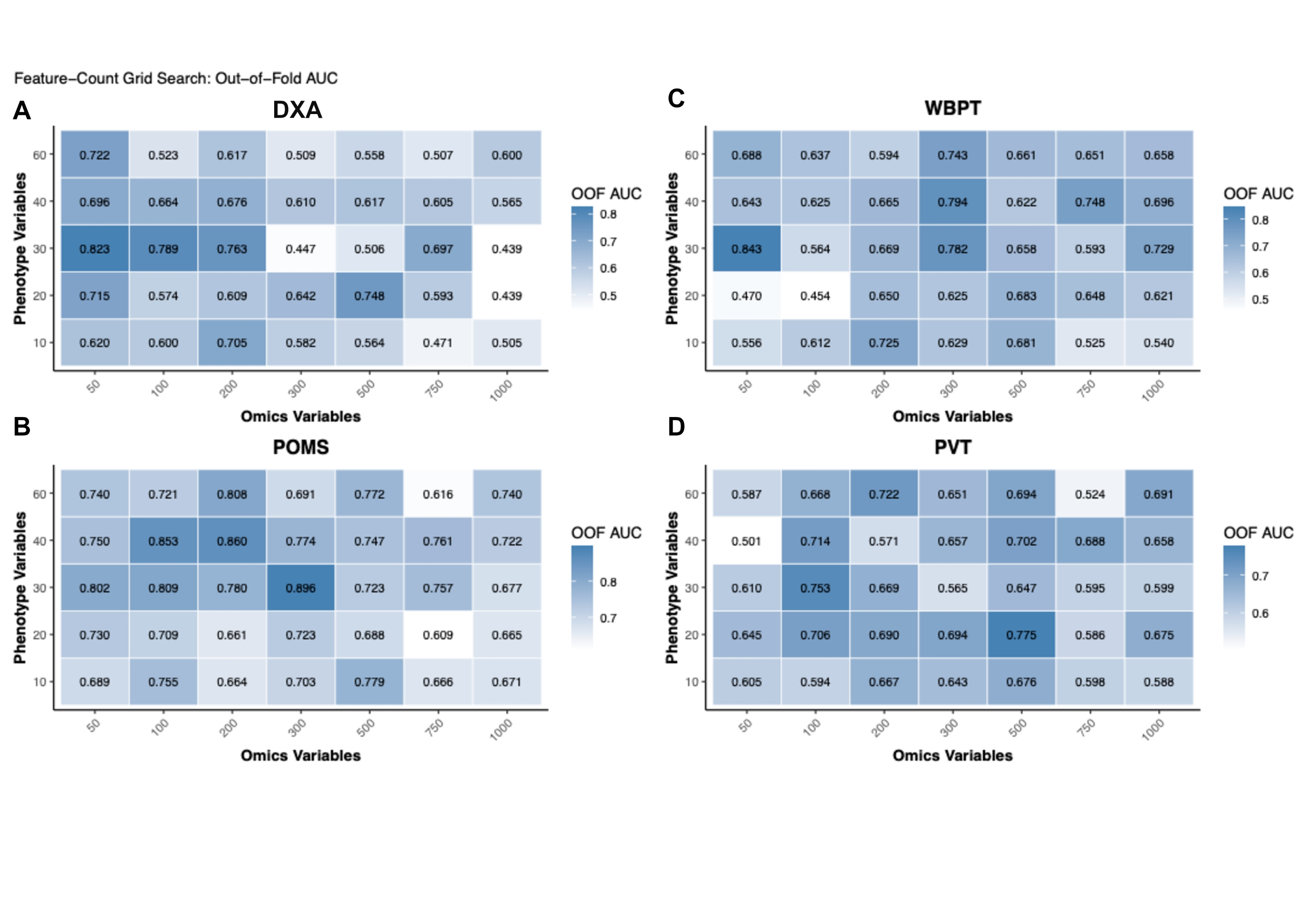

### Supplemental Figure 2

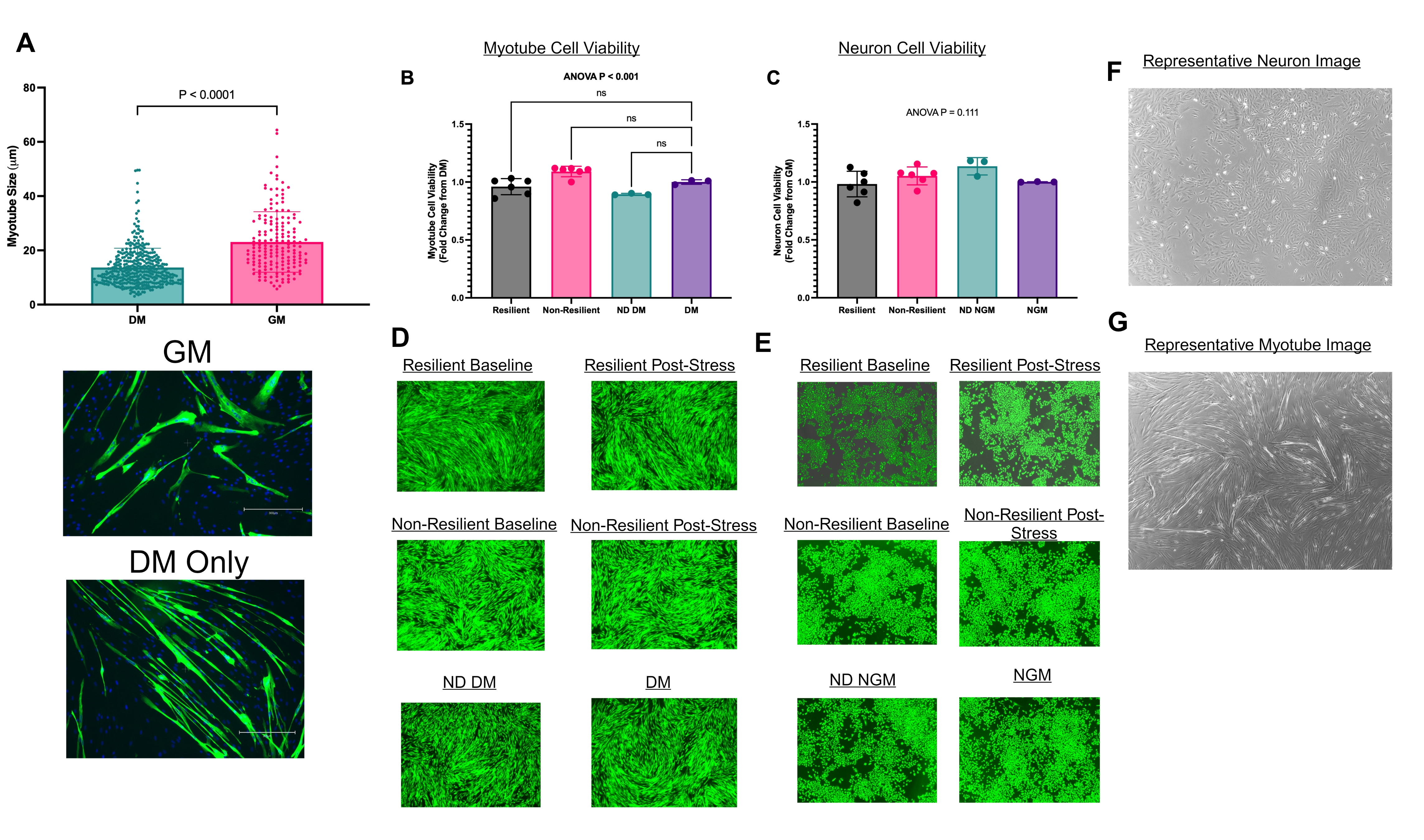

### Supplemental Figure 3

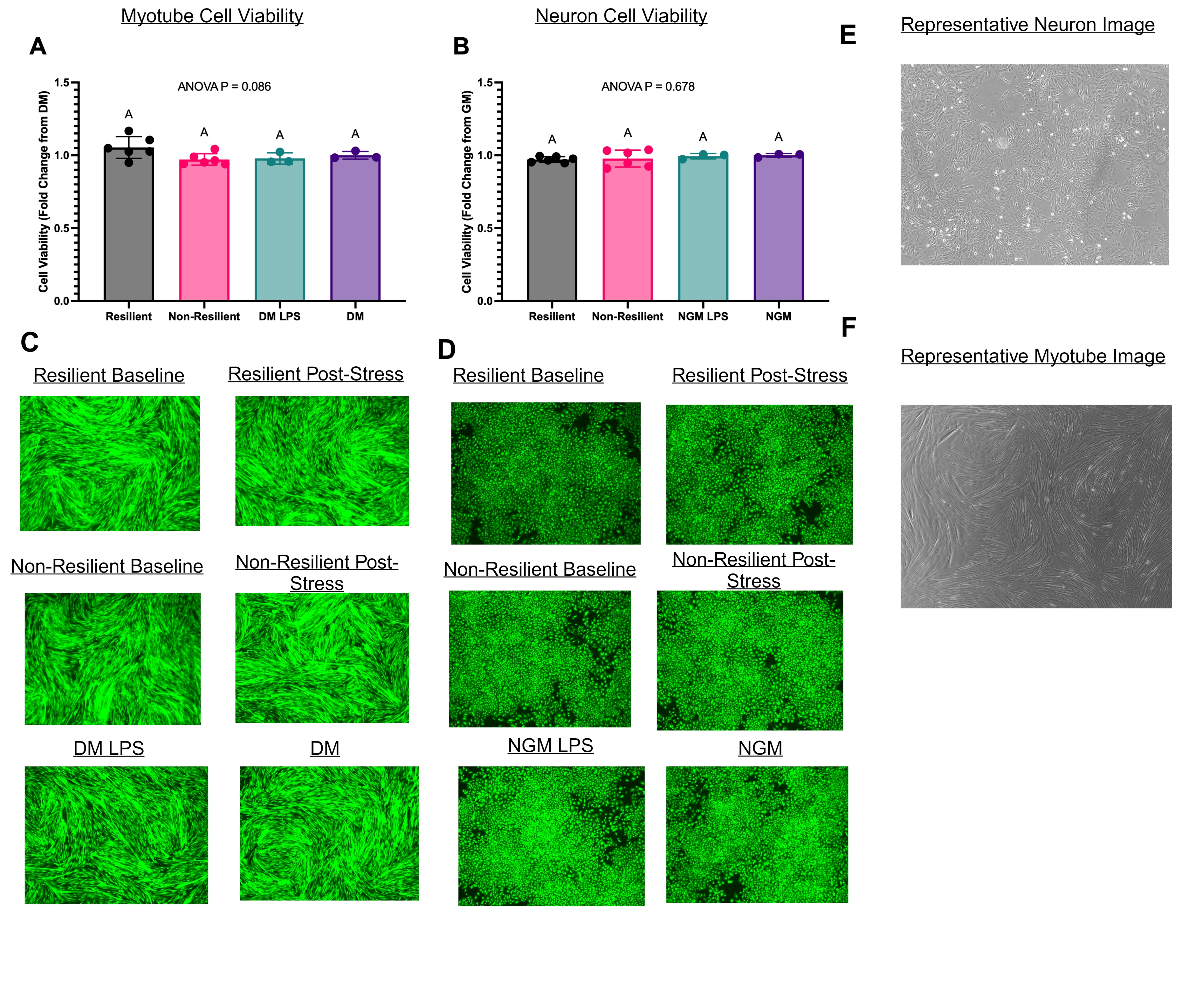
